# Neural crest-derived cardiomyocytes are rapidly activated following zebrafish heart injury and necessary for heart regeneration

**DOI:** 10.64898/2026.12.07.772055

**Authors:** Julia Whittle, Chelsea Herdman, Alexis V. Schmid, James A. Gagnon, H. Joseph Yost, Martin Tristani-Firouzi

## Abstract

Unlike mammals, zebrafish fully regenerate adult myocardium after heart injury. This process requires that terminally differentiated cardiomyocytes de-differentiate, proliferate, and re-differentiate to regenerate damaged tissue. However, the complex mechanisms orchestrating the cardiomyocyte injury response are not fully understood. Here, we identify the embryonic neural crest-derived cardiomyocyte (NC-Cm) lineage as an early and functionally important contributor to heart regeneration after cryoinjury. Ablation of NC-CMs during embryogenesis impairs subsequent myocardial regeneration. Moreover, NC-Cms localize to the injury border zone as early as 18 hours post injury and migrate within the injured myocardium. Spatial transcriptomic data at early regenerative stages reveal that a subset of cardiomyocytes that localize to the injury site border upregulate neural crest, heart primordium, and cell migration genes. Together, these findings identify NC-Cms as early responders to cardiac injury and support a model in which NC-Cms reactivate neural crest-associated and early cardiac development transcriptional programs during regeneration.

**Graphical Abstract:** Zebrafish retain an embryonic Neural Crest-derived cardiomyocyte lineage (NC-Cms) into adulthood. This cell population is necessary in adult zebrafish heart regeneration. Shortly after cardiac injury (12-18 hours post-injury), NC-Cms respond to wound signals, and upregulate cell migration, Neural Crest, and primordial heart tube-associated genes. NC-Cms infiltrate the injured tissue by 18 hours post injury, and remain in the injury site throughout regeneration.

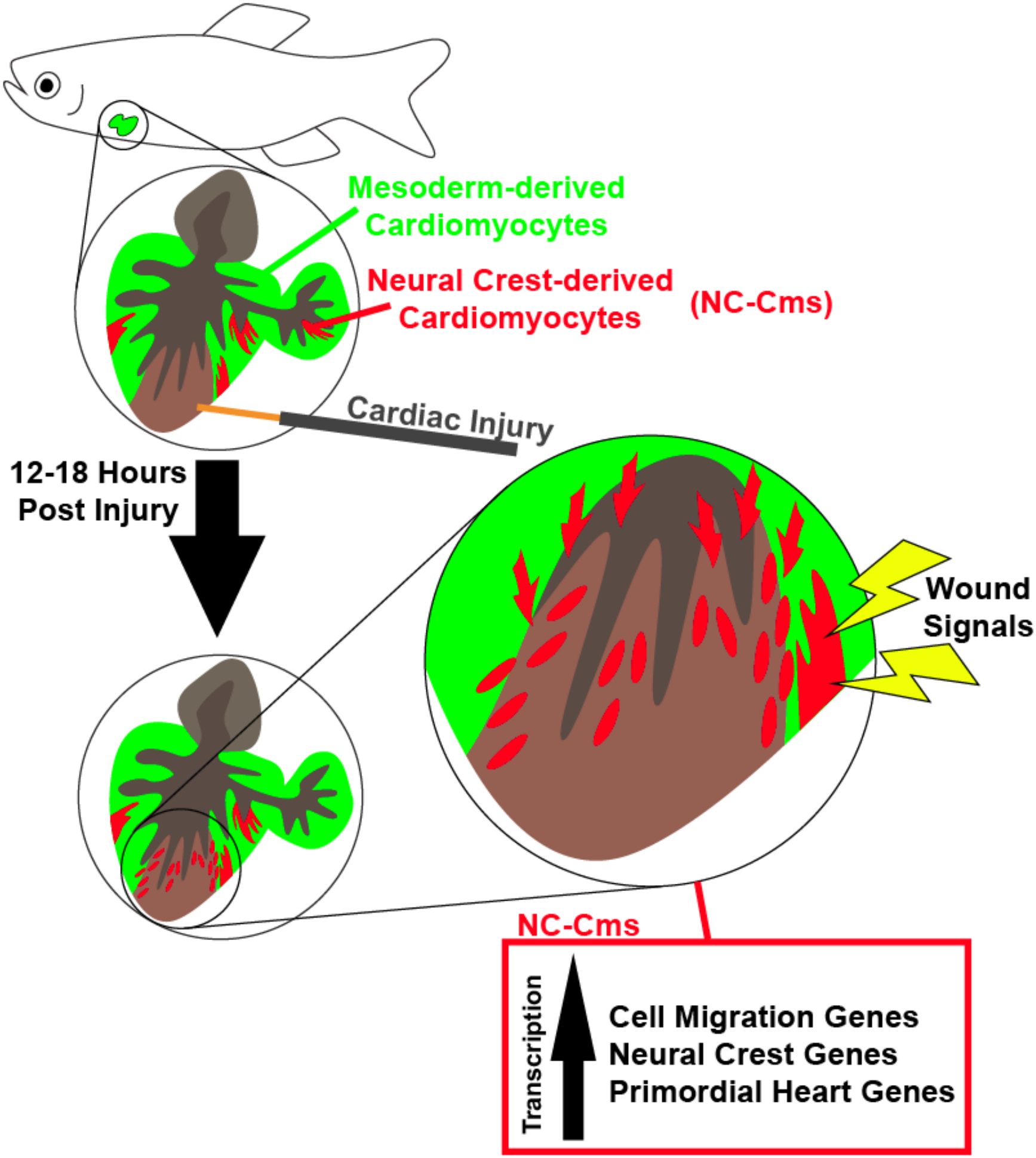

## Introduction

Adult zebrafish display remarkable regenerative capacity in tissues that fail to regenerate in mammals. The spinal cord, eye, and heart all demonstrate regenerative potential in zebrafish. Tissue-specific embryonic and developmental gene regulatory networks often reactivate to drive regeneration of these tissues, echoing the transcriptomic landscape of embryonic morphogenesis^1–3^. However, the intricacies of gene expression fluctuations driving these regenerative processes are not fully understood. Various cell types activate following heart injury in a complex network of signaling pathways and cell identity transformations^4–16^. Heterogenous cardiomyocyte (Cm) subpopulations have been previously described in facilitating heart regeneration, but the potentially unique injury response of the embryonic neural crest (NC)-derived cardiomyocyte (NC-Cm) lineage as a subpopulation of adult cardiomyocytes has been overlooked^4,12,16–18^.

NC-Cms are fully differentiated functional Cms in the adult zebrafish heart, derived from NC cells in embryogenesis^19^. Ablation of these cells during embryogenesis results in trabeculation defects and adult-onset hypertrophic cardiomyopathy^20^, indicating that this minority lineage retains functions that are not fully compensated by mesodermal-derived (Md)-Cms. The NC contribution to the myocardium is conserved in amniotes, with these cells being observed in mouse and chick^21,22^. Previous studies established that cells expressing the canonical NC gene *sox10* are required for zebrafish heart regeneration and that multiple components of the embryonic cardiac NC gene-regulatory network are reactivated after injury^21,23–26^. These findings implicate a NC-associated state in regeneration, but the developmental origin of these cells remains unknown.

The majority of previous work examining Cm de-differentiation and proliferation has focused on stages of cardiac regeneration from 3-30 days post injury^6,10,27,28^. However, recent transcriptomic data suggests Cm de-differentiation may begin as early as 12 hours post injury^29^. Here, we demonstrate early activation and migration of the embryonic NC-Cm lineage following heart injury, and present high-resolution spatial transcriptomic data supporting NC-Cm de-differentiation into a migratory NC-like state as early as 12hpCI.

## Results

### 1. The embryonic NC-Cm lineage is required for efficient adult zebrafish heart regeneration

To test if the embryonic lineage of NC-Cms is necessary in adult heart regeneration, a Cardiomyocyte Killswitch (*myl7*:loxp-eGFP-STOP-loxp-RFP-2A-mNTR) (Cm:KS) zebrafish line was crossed to a NC-driven *sox10*:Cre recombinase line. This results in Cm:KS;*sox10*:Cre embryos which express eGFP in Md-Cms, while NC-Cms express RFP and membrane-targeted nitroreductase (NTR), enabling their selective ablation by metronidazole (MTZ). Embryos were treated with MTZ to ablate NC-Cms from 30-48 hpf (NC-Cm^ab^)(**Figure 1A, Supplemental Figure 1A**). Control siblings were treated with DMSO^20^. These fish were grown to adulthood and subjected to cyro-injury (CI) or sham injury (SI)^8,30,31^. At 30dpCI, hearts were collected to evaluate for successful heart regeneration. Fixed ventricle sections were stained via AFOG, and collagen-rich scar area percentage was calculated in multiple sections from each ventricle (**Figure 1**).

**Figure 1.**
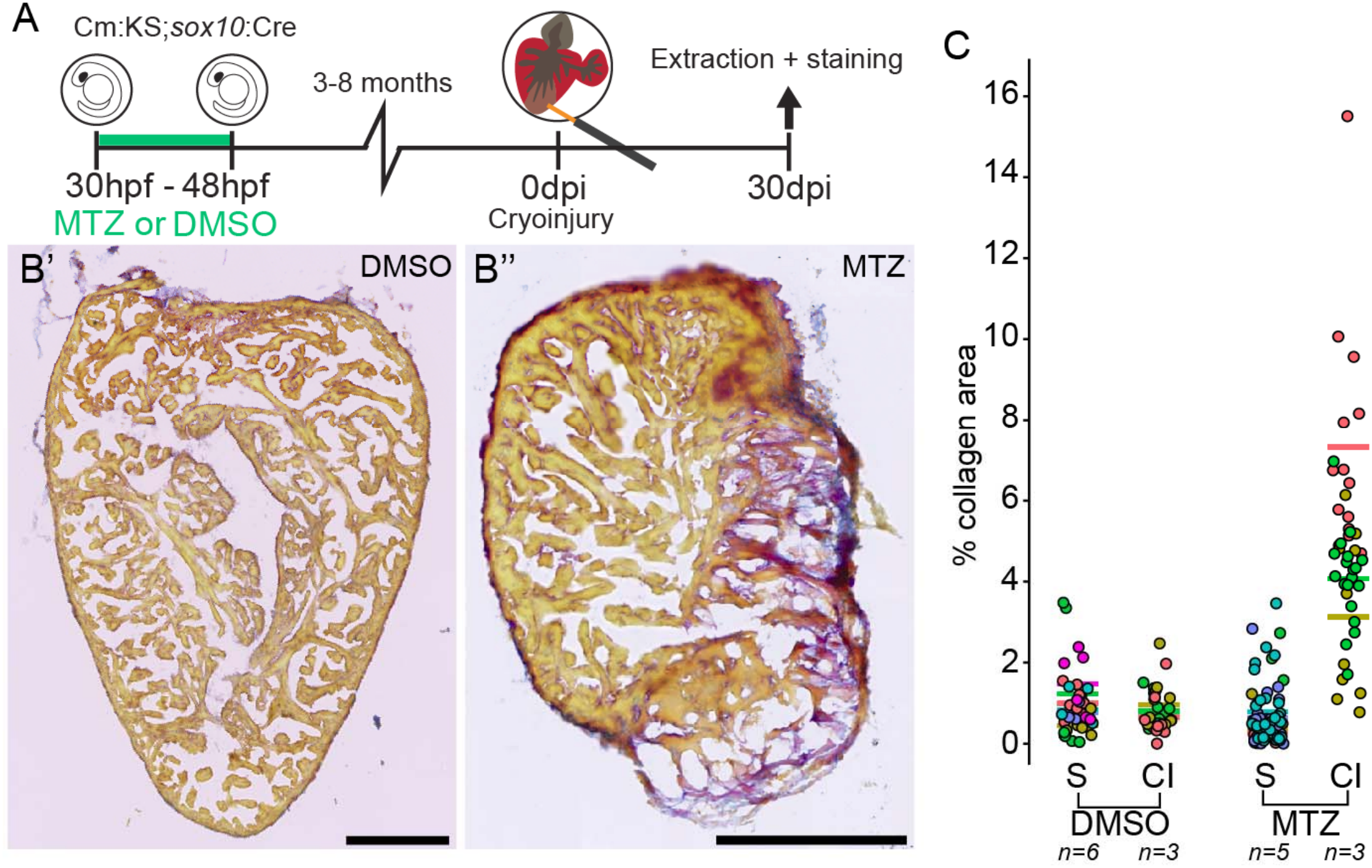
The embryonic NC-Cm lineage is necessary in zebrafish heart regeneration. (A) Schematic of embryo treatment and cryoinjury. Cm:KS;*sox10*:Cre embryos are treated with MTZ (ablating NC-Cms) or DMSO (control treatment) from 30-48hpf. Embryos are grown to adulthood (3-8 months post fertilization) and undergo cryoinjury to the ventricle. At 30dpCI, hearts are extracted for AFOG staining. (B) Representative AFOG-stained ventricles at 30dpCI showing myocardium (orange) fibrin(red) and collagen-rich scar tissue (blue). The control ventricle shows the scar has resolved with minimal scarring (B’). The NC-Cm^ab^ ventricle displays significant collagen-rich scar tissue and fibrin indicating regeneration defects. Scale bars 100 μm. (C) Quantification of scar tissue coverage at 30dpCI in control and NC-Cm^ab^ ventricles. Multiple sections from individual hearts were quantified for scar tissue area (points of the same color indicate sections from the same ventricle). Horizontal bars indicate the average scar tissue percentage in each ventricle quantified. Both DMSO and MTZ-treated fish display low scarring at 30dpSI. At 30dpCI, DMSO-treated fish display low scarring, but MTZ-treated fish show significant scarring. Statistical significance was calculated using the average collagen area percentage per ventricle. (2-way ANOVA: Drug p = 0.021;Injury p = 7.44·10^-4^ ; Drug∼Injury p = 3.07·10^-4^)

All SI resulted in minimal collagen staining. Control non-ablated siblings displayed little scar tissue at 30dpCI, while NC-Cm^ab^ fish displayed significant scarring in the ventricle, indicating impaired ability to regenerate the myocardium (**Figure 1B,C, Supplemental Figures 2-5**). These data indicate that the embryonic NC-Cm lineage is required for proper cardiac regeneration in adulthood.

### 2. NC-derived cells are active in the injury site throughout heart regeneration

To observe the NC lineage throughout the stages of heart regeneration, the *ubb*:Zebrabow;*sox10*:CreERT2 transgenic line was used (**Supplemental Figure 1B**)^32,33^. Embryos were treated with 4-OHT from 6-24hpf to recombine the *ubb*:Zebrabow transgene and stably label the embryonic NC lineage. Because this fluorescent transgene is ubiquitously driven, the embryonic NC lineage is distinguishable at all stages of heart regeneration regardless of Cm de-differentiation at any stages post-injury. These fish were grown to adulthood and subjected to ventricle CI (**Figure 2A**).

**Figure 2.**
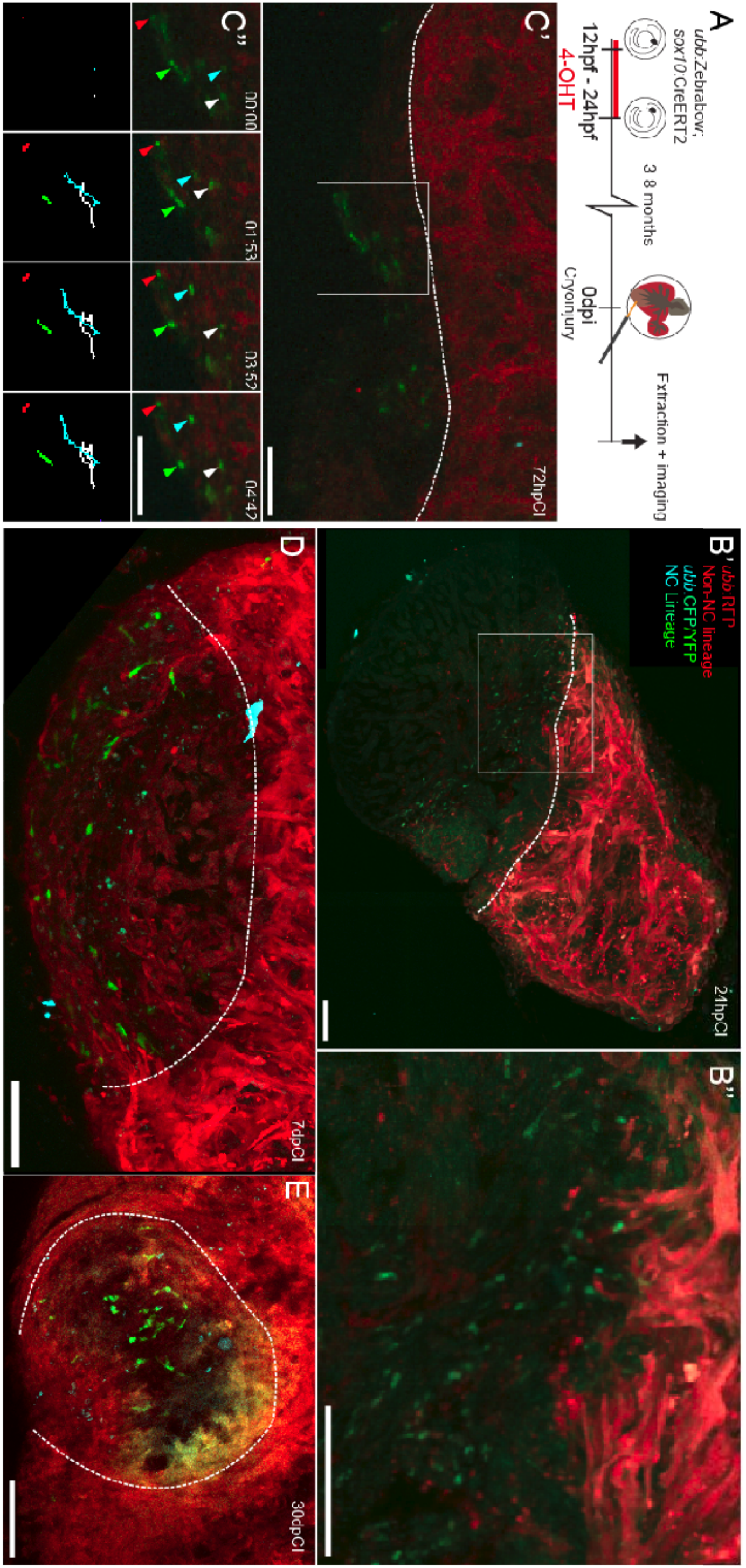
The Neural Crest lineage is active in the injury site throughout heart regeneration. (A) Schematic of embryo treatment and cryoinjury. *ubb*:Zebrabow;*sox10*:CreERT2 embryos were treated with 4-OHT between 12 - 24hpf, inducing recombination of the *ubb*:Zebrabow transgene. Embryos are grown to adulthood (3-8 months post fertilization) and undergo cryoinjury to the ventricle. Live hearts were extracted at various time points post injury for live slice culture imaging. (B) At 24hpCI, NC-lineage (cyan, green) is present in the injury site (below dotted line). Detail of white box in B’ is enlarged in B’’. NC-lineage appears close to injury border zone. (C) Time lapse of ventricle slice culture at 72hpCI; NC-lineage is present in injury site (below dotted line). Time lapse stills (C’’) show motility of NC-lineage in the injury site. Colored arrows correspond to progressive lines representing movement of individual cells. Time points in hh:mm format starting at 72hpCI. (D) At 7dpCI, NC-lineage cells are present in injury site (below dotted line). NC-lineage cells appear further from injury border zone than earlier time points. (E) At 30dpCI, ventricle has significantly regenerated. NC-lineage is present in remaining injury site (below dotted line). (Scale bars 100 μm).

At various time points post-injury, ventricles were extracted and sectioned via vibratome for live-imaging^34^. As early as 24hpCI, embryonic NC-lineage cells were present within the injury site, proximal to the injury site border (**Figure 2B**). NC-lineage cells were detected within the injured tissue throughout regeneration, including 3, 7, 14, and 30dpCI (**Figure 2, Supplemental Figure 6**). Additionally, live time-lapse imaging reveals motility of these cells at 3dpCI, 7dpCI, and 14dpCI (**Figure 2C, Movies 1-3**). Interestingly, NC-lineage cells within the injury site appear to lose motility by 30dpCI, indicating possible re-differentiation into non-motile Cms (**Movie 4**). Taken together, these observations suggest that NC-derived cells accumulate early at the injury border and that lineage-labeled cells remain associated with the injury throughout the regeneration process.

### 3. NC-Cms respond to Notch and activate rapidly following heart injury

Notch signaling is necessary in zebrafish heart regeneration, with Notch pathway genes upregulated early as 1 day post injury^35^. However, previous studies have examined the effect of Notch on Cms at later time points, demonstrating endocardial Notch signaling is necessary for Cm proliferation at 7 days post injury^36,37^. To better understand the potential role of Notch signaling at early regenerative stages with respect to Cm lineage, a Notch-responsive reporter was used (tp1:d2GFP)^38^.This transgene was crossed into the *sox10*:Cre line, which was then crossed to a BFP-expressing Cm:KS transgenic line (*myl7*:loxp-BFP-STOP-loxp-RFP-2A-epNTR) (bCm:KS) to generate bCm:KS;*sox10*:Cre;tp1:d2GFP zebrafish. This combination of transgenes allows for identification of both NC-Cms and Md-Cms as well as Notch-responsive cells. These fish were grown to adulthood and subjected to ventricle CI.

The rapid appearance of embryonic NC-lineage cells observed in the injury site by 24hpCI prompted earlier investigation of NC-Cms post-injury-18hpCI. Because the half-lives of RFP and GFP proteins are typically reported to be relatively long (>24 hours), NC-Cm/Md-Cm lineage is detectable at this early time point, regardless of possible recent de-differentiation downregulating *myl7*-driven transgenes ^39–42^.

At 18hpCI, hearts were extracted and sectioned via vibratome for live slice culture imaging. NC-Cms appeared to disproportionately accumulate at the CI site border (**Figure 3A,B, Supplemental Figure 7,8**). Additionally, Notch-responsive cells were present in the injured tissue, proximal to the CI border zone. Many of these Notch-responsive cells were also positive for RFP signal, indicating these double-positive cells are Notch-responsive NC-Cms (**Figure 3A,C, Supplemental Figure 9**). Time-lapse imaging at 18hpCI also shows Notch-responsive NC-Cms migrating within the CI site (**Movie 5**). These data suggest that NC-Cms close to the CI border zone may be responding to Notch signaling at early stages post-injury and migrating into the CI site.

**Figure 3.**
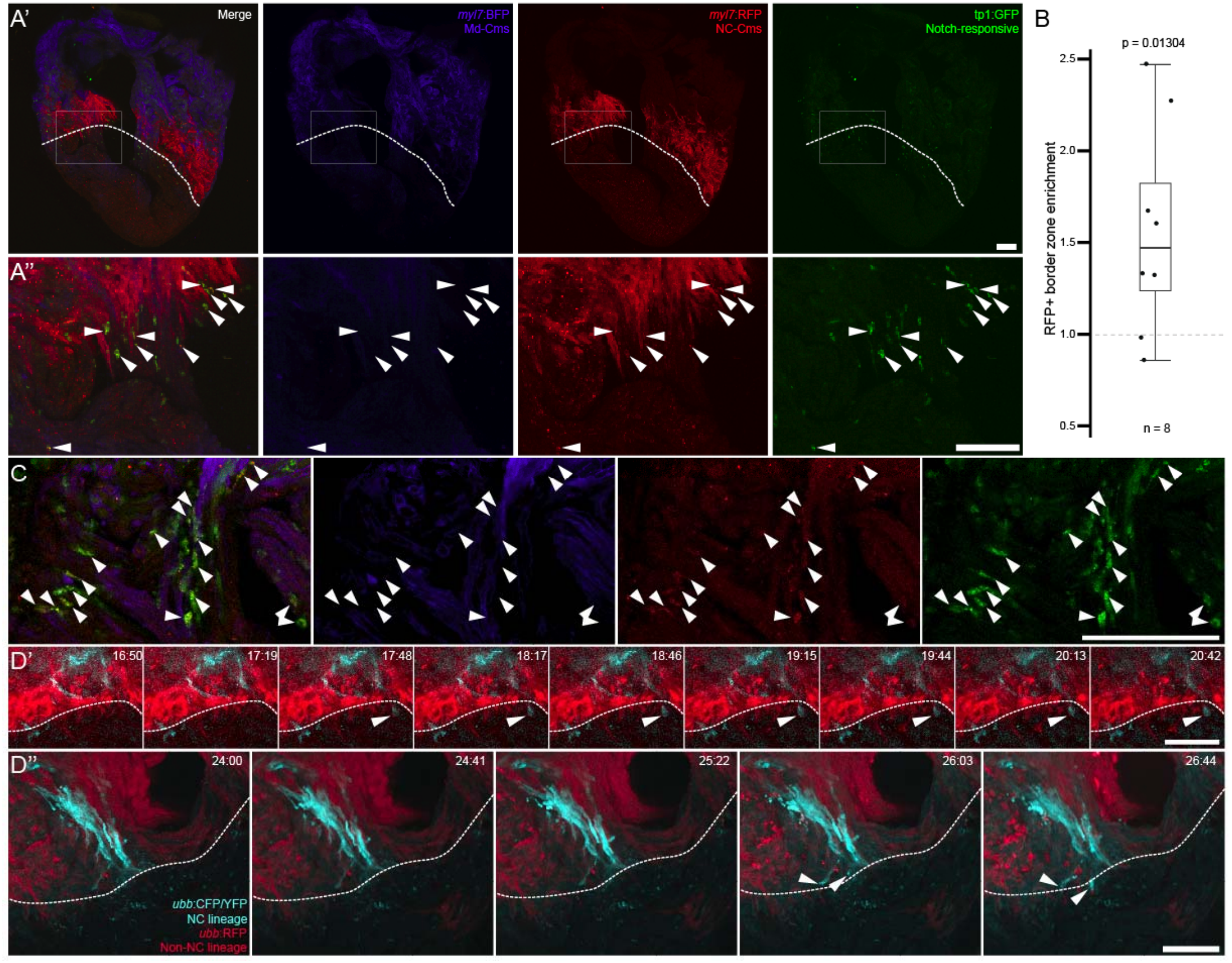
NC-Cms rapidly activate in the border zone following cryoinjury. (A) Cm:KS-BFP;*sox10*:Cre;tp1:d2GFP zebrafish ventricle at 18hpi. (A’)The border zone surrounding the cryoinjury site (below dotted line) is enriched with RFP+ NC-Cms (red) compared to Md-Cms (blue). (A’’) Detail insert of box in A’ at the border zone. A portion of Notch-responsive cells (GFP+) in the border zone are RFP+, indicating recent NC-Cm cell lineage (white arrowheads). (B) Quantification of border zone RFP+ enrichment relative to the entirety of the non-injured tissue at 18hpCI (%RFP+ in the border zone / %RFP+ in non-injured ventricle tissue). Box denotes 1^st^ and 3^rd^ quartiles and median. p value = 0.01304 (1-tailed T test), *n* = 8. (C) High-resolution images of Cm:KS-BFP;*sox10*:Cre;tp1:d2GFP zebrafish ventricle injury site at 18hpi. Recent NC-Cm cells (red) in the injury site are notch-responsive (green). (D) Time-lapse stills of *ubb*:Zebrabow;*sox10*:CreERT2 ventricles extracted at 12hpi(D’) and 24hpi(D’’). NC-lineage (cyan) cells appear to move (white arrowheads) toward injury site (below dotted line). Time points in hh:mm format indicating time passed post injury. Scale bars 100 μm.

To capture the initial NC-Cm migration into the injury site, an earlier time point post injury (12hpCI) was investigated. *ubb*:Zebrabow;*sox10*:CreERT2 that had been treated with 4-OHT in embryogenesis to label embryonic NC lineage cells were used to distinguish NC-lineage cells. Zebrafish were grown to adulthood, and subjected to ventricle CI. Ventricles were extracted at 12hpCI, and sectioned via vibratome for live time lapse slice culture imaging. NC-lineage myocardial cells bordering the CI site were examined, and instances of these cells pushing towards the CI cite were observed (**Figure 3D**).

### 4. Cryoinjury induces multiple early cardiomyocyte transcriptional states

To better understand the spatial and transcriptional dynamics driving the early Cm response to cryo-injury, we performed single-cell resolution spatial transcriptomics at early post-injury stages. Cryo-injured ventricles from adult Cm:KS;*sox10*:Cre zebrafish were collected at 12, 18, and 24 hpCI, with uninjured ventricles serving as controls (n = 3 biologically independent hearts per condition; n = 12 total). Segmented cells from all samples were filtered for ventricle localization and sequencing quality, resulting in an average of 2,650 cells per sample with 31,799 cells total. Cells from all samples were pooled for unbiased clustering and downstream analysis.

Initial hierarchical clustering revealed 15 transcriptional clusters. Clusters 13 and 14 each contained fewer than 400 cells and displayed poor transcriptome recovery. Therefore, these clusters were excluded from subsequent analysis, leaving 13 clusters for downstream analysis. (**Figure 4**). Clusters 0-11 expressed adult and/or embryonic Cm-associated genes, whereas cluster 12 was enriched for hemoglobin transcripts (**Figure 4B, Supplemental Table 1**).

**Figure 4.**
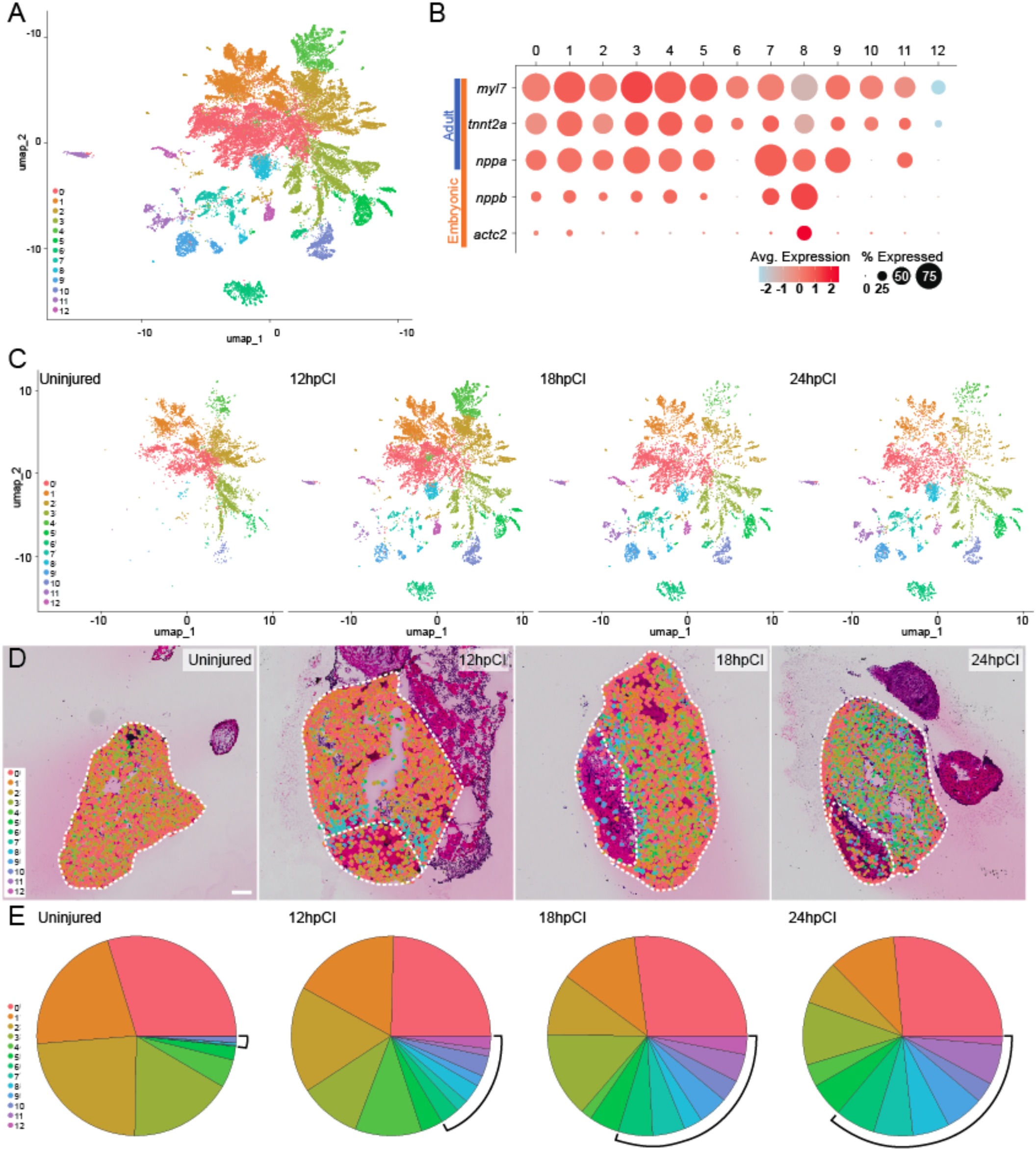
Single cell spatial transcriptomics reveals emerging cell populations as early as 12hpCI. (A) UMAP plot of unbiased cell clustering (Clusters 0-12). Cells from all time points were pooled for clustering and analysis (B) Dotplot of embryonic and adult cardiomyocyte gene expression by cluster. Each cluster robustly expresses adult or embryonic Cm markers except for cluster 12, which is enriched for hemoglobin genes (Table X). (C) UMAP plots split by time point. Clusters 0-5 have strong representation across all timepoints. Clusters 6-12 are weakly present or absent in the uninjured sample, but robustly present at 12hpCI, 18hpCI, and 24hpCI. (D) UMAP clusters mapped onto spatial transcriptomic ventricle sections. Dotted lines denote ventricle (all timepoints) and injury site (12hpCI, 18hpCI and 24hpCI). Scale bar 100 µm. (E) Pie charts of cluster percentage by sample timepoint. Clusters 6-14 significantly expand in injured samples (bracketed on pie charts).

When visualized by time point, clusters 0-5 were strongly represented across uninjured and injured ventricles, whereas clusters 6-12 were weakly present or absent in uninjured samples and readily detected after injury (**Figure 4C, D**). Seven clusters (clusters 6-12) were significantly enriched in post-injury samples (**Figure 4E, Supplemental Figure 10, Table 1**). These injury-induced clusters differed in the timing of their enrichment across the timepoints under study, indicating that the early Cm response to cryoinjury is transcriptionally heterogeneous.

**Table 1.** Cell count and percentage by cluster and sample time point.

| **Cluster** | **Uninjured** |  | **12hpCI** |  | **18hpCI** |  | **24hpCI** |  |
|---|---|---|---|---|---|---|---|---|
| 0 | 1624 | 29.72% | 2862 | 24.29% | 2084 | 26.13% | 1662 | 25.27% |
| 1 | 1178 | 21.56% | 2029 | 17.22% | 982 | 12.32% | 681 | 10.36% |
| 2 | 1281 | 23.44% | 2002 | 16.99% | 763 | 9.57% | 451 | 6.86% |
| 3 | 919 | 16.82% | 1158 | 9.83% | 1064 | 13.34% | 640 | 9.73% |
| 4 | 249 | 4.56% | 1255 | 10.65% | 138 | 1.73% | 228 | 3.47% |
| 5 | 120 | 2.20% | 417 | 3.54% | 375 | 4.70% | 349 | 5.31% |
| 6 | 8 | 0.15% | 359 | 3.05% | 426 | 5.34% | 406 | 6.17% |
| 7 | 3 | 0.05% | 236 | 2.00% | 404 | 5.07% | 399 | 6.07% |
| 8 | 21 | 0.38% | 350 | 2.97% | 231 | 2.90% | 374 | 5.69% |
| 9 | 2 | 0.04% | 202 | 1.71% | 370 | 4.64% | 391 | 5.95% |
| 10 | 56 | 1.02% | 385 | 3.27% | 276 | 3.46% | 207 | 3.15% |
| 11 | 2 | 0.04% | 138 | 1.17% | 344 | 4.31% | 405 | 6.16% |
| 12 | 1 | 0.02% | 241 | 2.04% | 230 | 2.88% | 89 | 1.35% |
| 13 | 0 | 0.00% | 71 | 0.60% | 155 | 1.94% | 168 | 2.55% |
| 14 | 0 | 0.00% | 80 | 0.68% | 132 | 1.66% | 126 | 1.92% |

Among the injury-enriched clusters, cluster 8 was nearly absent in uninjured ventricles (0.38%), increased by 12 hpCI (2.97%) and further increased by 24 hpCI (5.69%) (**Figure 4E**, **Table 1**). Thus, we next examined the spatial distribution and transcriptional programs of this early injury-associated Cm state.

### 5. An early injury-border cardiomyocyte state is enriched for cardiac developmental, neural crest-associated and remodeling gene programs

To identify transcriptional programs induced shortly after cryoinjury, we compared genes upregulated at 12, 18, and 24 hpCI with the uninjured baseline. Gene set enrichment analysis revealed enrichment of neural crest and developing heart tube pathways, as well as cell migration and NC cell migration (**Figure 5A, Supplemental Figure 11**). The injury-induced gene set was also enriched for transcripts associated with MAPK, Rho GTPase, and integrin-mediated signaling pathways (**Figure 5A**). Spatial mapping of these gene sets showed increased expression after injury, with the strongest signal adjacent to the injury site (**Figure 5C, Supplemental Figures 12,13**). Representative genes from these pathways were strongly expressed in cluster 8 after injury (**Figure 5B**). These data reveal that heart tube, NC-associated, and migration-related transcriptional signatures were not uniformly represented across Cm clusters, but instead were concentrated within a spatially defined early injury response.

**Figure 5.**
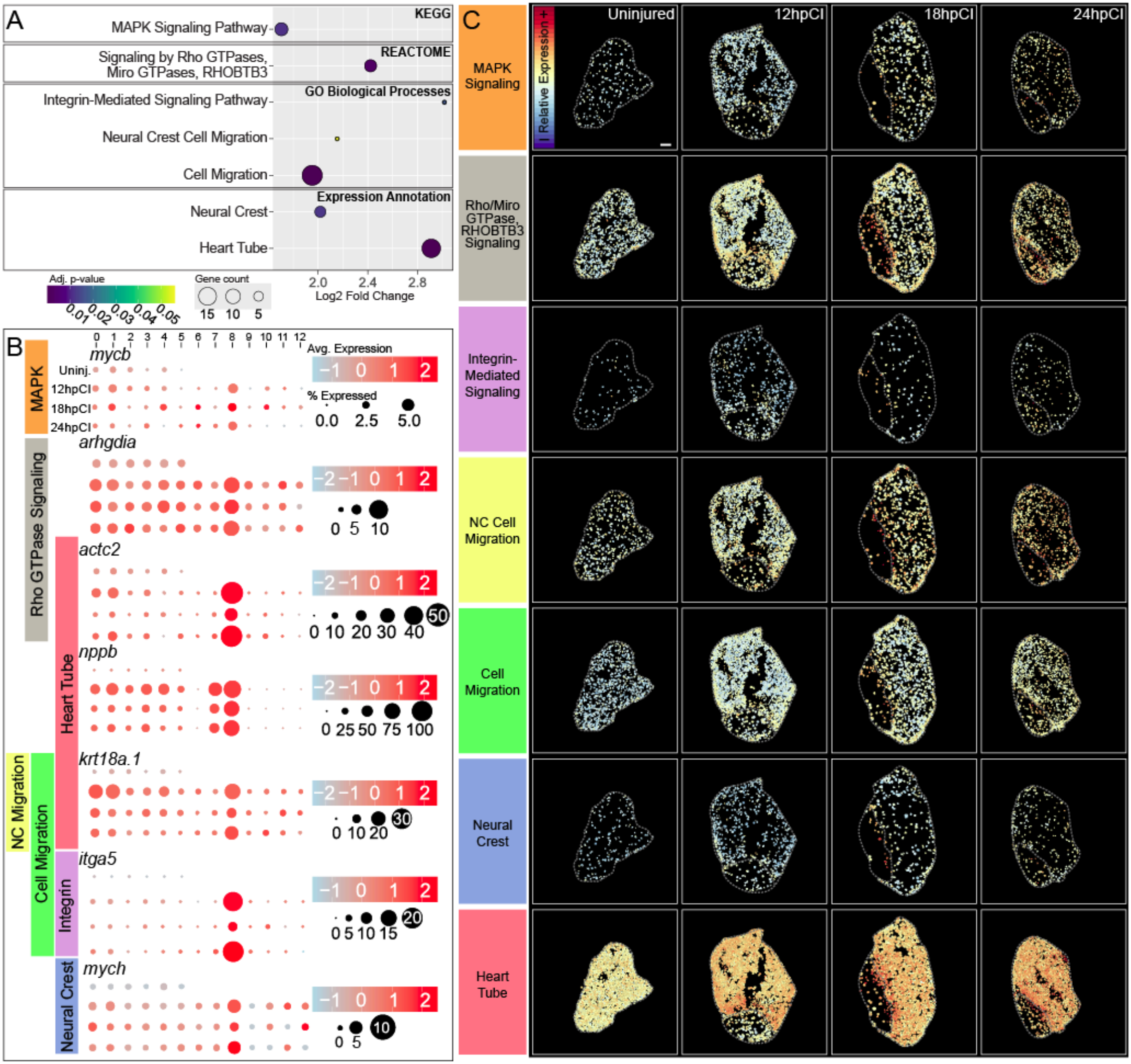
Developmental gene programs and signaling pathways are upregulated in the injury border after heart injury. (A) Gene set enrichment analysis of genes upregulated post-injury. Signaling pathways such as MAPK, Rho GTPase, and Integrin-mediated signaling are upregulated post-injury. Genes associated with cell migration and Neural Crest cell migration are upregulated post-injury. Heart Tube and Neural Crest tissue expression annotations are also upregulated following injury. (B) Expression of genes from selected gene set annotations by cluster and timepoint. These genes are upregulated following injury, with intensely strong expression in cluster 8. (C) Expression of indicated gene sets mapped spatially across timepoints. Broad upregulation of gene expression for each gene set is visible throughout the heart, with stronger expression in the injury site and injury border. Scale bar 100 µm.

The keratin intermediate filament genes *krt18a.1* and *krt8,* expressed in migratory NC cells during embryogenesis and implicated in corneal regeneration^43^, were markedly upregulated after injury. *krt18a.1* showed modest enrichment in cluster 8 and both genes were increased in the injured ventricles. This upregulation, along with upregulation of other NC migration and NC-associated genes near the border, is consistent with early reactivation of a NC-associated migratory program following cardiac injury (**Figure 5, Supplemental Figure 11**).

In addition to these developmental, cell migration, and signaling-associated signatures, *ankrd1a* and *serpine1* displayed significant upregulation in the injury border zone. Both genes were significantly enriched in cluster 8 (**Figure 6, Supplemental Figure 14**) and were previously implicated in cardiac regeneration. *ankrd1a* is associated with de-differentiating Cms in the regenerating zebrafish heart^44^, while Serpine1 facilitates regeneration in neonatal heart^45^. Together, these genes provide candidate markers of the early injury-border Cm state.

**Figure 6.**
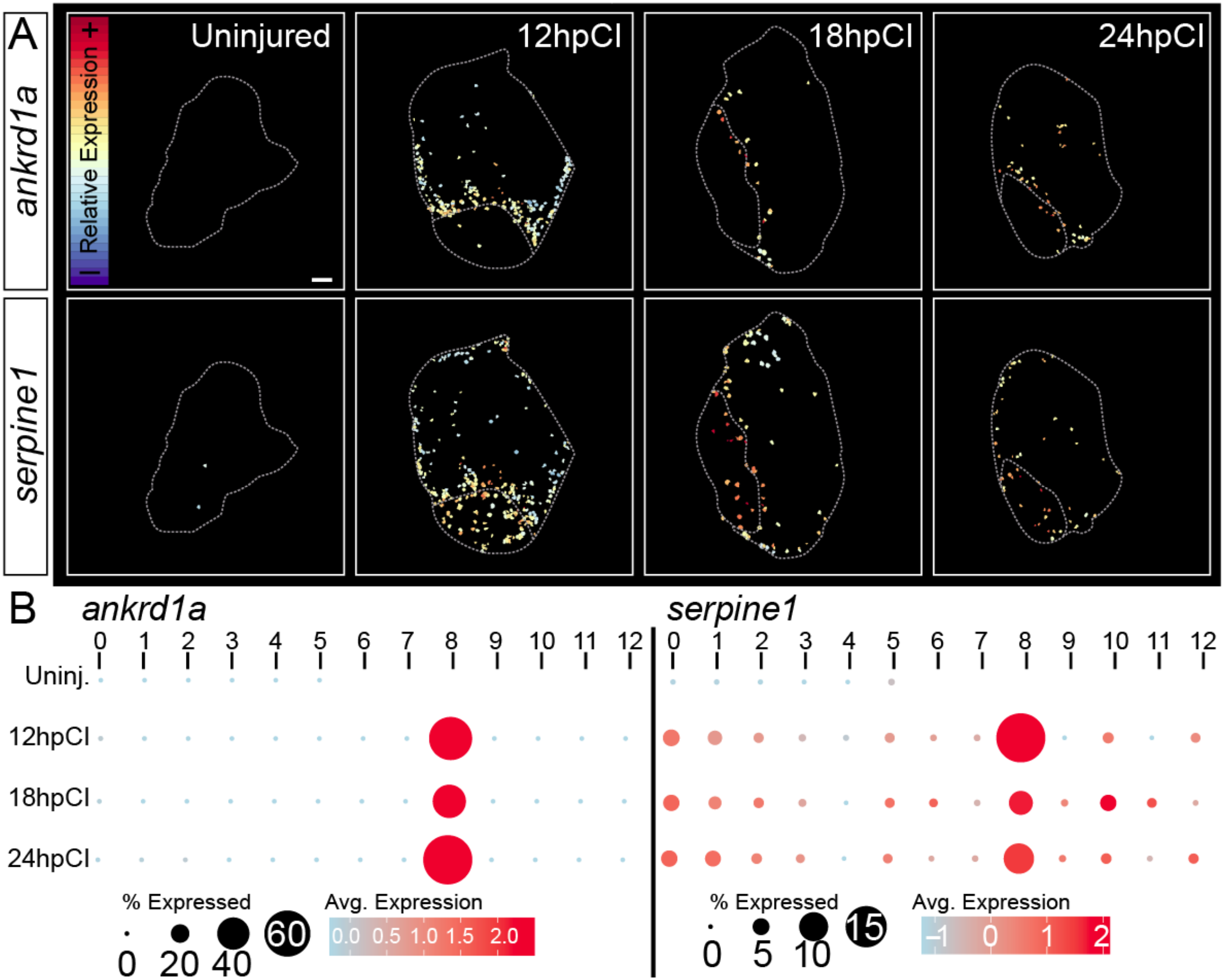
*ankrd1a* and *serpine1* show are strongly expressed at the injury site and injury border. (A) Spatial distribution of *ankrd1a* and *serpine1* expression. Expression is strongly upregulated by 12hpCI, with intense expression in the injury site and border zone. Scale bar 100 μm. (B) Dot plots of *ankrd1a* and *serpine1* by cluster and time point. Expression of both genes is concentrated in cluster 8 starting at 12hpCI.

Among the injury-enriched clusters, cluster 8 displayed the greatest number of differentially upregulated genes (**Supplemental Table 1**), increased in representation after injury (**Figure 4E**), and localized disproportionately to the injury border zone (**Figure 7A**). Gene set burden analysis of cluster 8 markers confirmed enrichment for genes associated with developing heart, NC, cell migration, and remodeling-associated signaling pathways in both zebrafish and mammalian annotation sets (**Figure 7B**). These findings define cluster 8 as an early injury-border Cm state with a developmental and migration-associated transcriptional signature. Its timing and spatial localization are consistent with the independently observed NC-Cm response to injury (**Figures 2, 3**), supporting a model in which NC-Cms preferentially contribute to this activated border-zone state.

**Figure 7.**
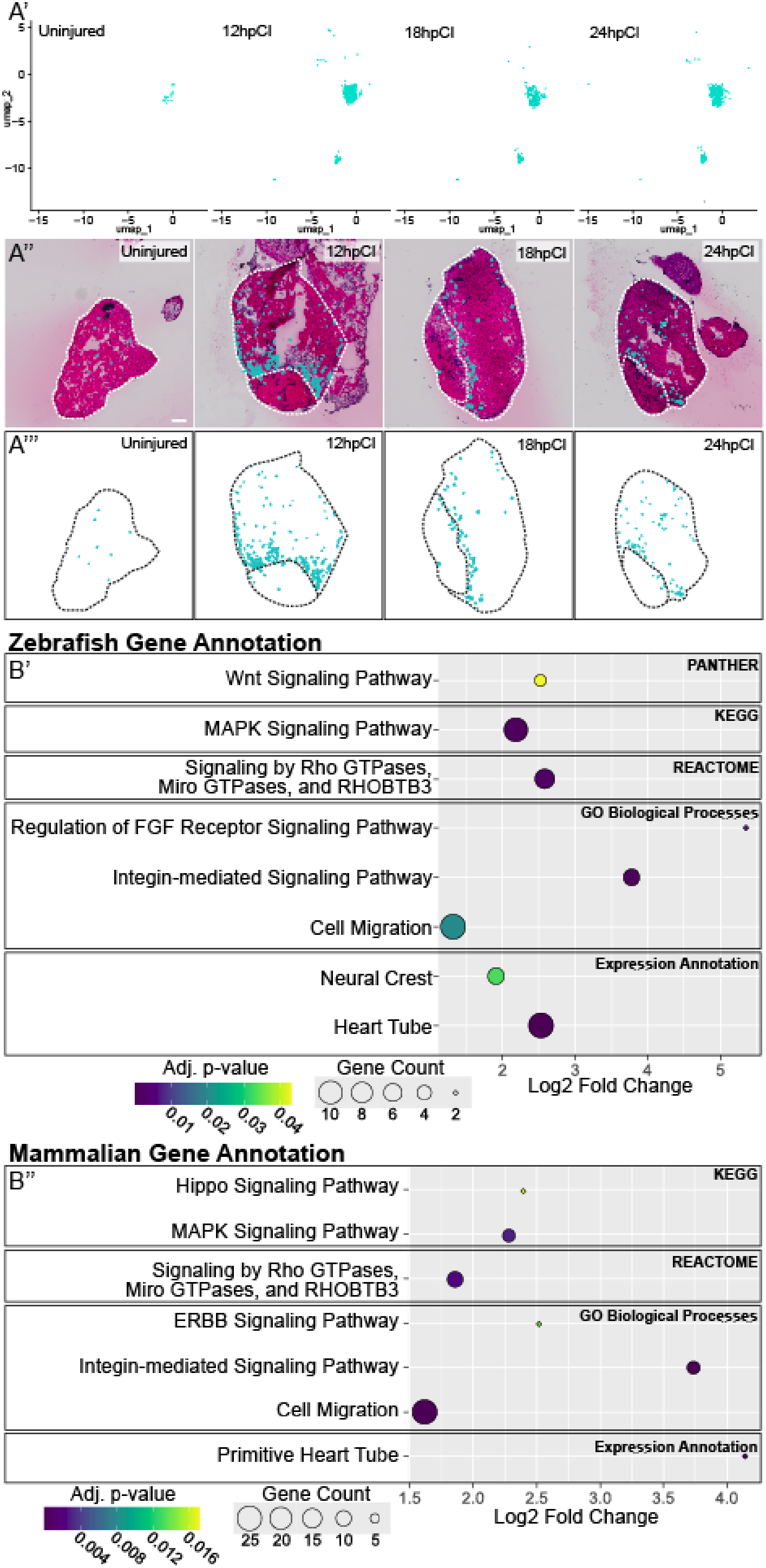
Cluster of border-zone cardiomyocytes is enriched for Neural Crest, Heart tube, and cell migration genes. (A) UMAP projection (A’) and spatial distribution (A’’, A’’’) of cluster 8 cells. The number of cells expands rapidly after injury, and cells are concentrated in the injury border zone. Scale bar 100 µm. (B) Gene set burden analysis of genes upregulated in cluster 8. This cluster is enriched for heart tube and Neural Crest genes, as well as cell migration-associated genes in both Zebrafish (B’) and mammalian (B’’) gene set annotations. Burden analysis also revealed upregulation of signaling pathway genes, including Wnt, Hippo, MAPK, Rho family GTPases, FGF, ERBB and Integrin-mediated cell signaling.

## Discussion

Zebrafish are a powerful vertebrate model for identifying mechanisms that distinguish regenerative healing from the fibrotic response to injury in the mammalian heart^10^. Regeneration is accomplished primarily by pre-existing Cms that transiently repress mature Cm functions, reactivate developmental programs, proliferate, and subsequently redifferentiate^6,10,27,28^. Cells expressing the canonical NC gene *sox10* are required for zebrafish heart regeneration and embryonic cardiac NC gene-regulatory networks are reactivated after injury^21,23–26^. While these findings implicate a NC-associated state in regeneration, they do not resolve its developmental origin. Using a lineage-resolved approach, we observe NC-Cms as a rapidly mobilized Cm population at the injury border zone. Our spatial transcriptomic data identify an early border-zone Cm state enriched for early cardiac developmental, migratory and NC-associated transcriptional programs. Embryonic ablation of the NC-Cm lineage impairs subsequent regeneration. Together, these findings support a model in which the initial NC signature observed at the injury border zone may reflect reactivation of a developmental program within pre-existing NC-Cms.

Our developmental lineage-tracing systems permanently mark NC ancestry independently of gene expression at the time of injury. Using this lineage-resolved approach, we identify NC-Cms, a population comprising ∼12% of adult zebrafish Cms^46^, as a rapidly mobilized Cm population at the injury border zone. NC-Cms are enriched at the border by 18 hpCI and live imaging shows NC-lineage cells moving within the border zone and injured tissue. At 7 dpCI, lineage-labeled cells are interspersed with other cells in the regenerating tissue and NC-lineage cells remain detectable within the injury region at 30 dpCI. These observations indicate that the NC lineage responds rapidly to injury and remains associated with the injured tissue throughout the stages of regeneration examined.

Earlier work found that embryonic *sox10*-lineage Cms are present but not significantly enriched within regenerating myocardium at 14 dpCI^23^, indicating that NC-Cms do not disproportionately contribute to new muscle. Our embryonic ablation data further extend these findings by demonstrating that loss of NC-Cms impairs efficient regeneration in adulthood. Collectively, these observations suggest an intriguing possibility that NC-Cms respond early to injury and promote regeneration in part by supporting the regenerative competence of neighboring Md-Cms. We previously showed that NC-Cms interact with neighboring Md-Cms during cardiac development^46^. During ventricular trabeculation, NC-Cms express the Notch ligand *jag2b* and are positioned adjacent to Notch-responsive Cms. Genetic ablation of NC-Cms during embryogenesis results in altered Notch signaling and aberrant trabeculation patterns^46^. These findings suggest that NC-Cms influence the behavior of neighboring Cms through localized signaling. In the injured adult heart, we find that a subset of NC-Cms is itself Notch-responsive by 18hpCI, placing this lineage among the cells receiving Notch signals early after injury. While speculative, these findings raise the possibility that NC-Cms respond to signals in the injured environment and, in turn, influence the regenerative response of neighboring Cms.

Our spatial transcriptomic data provide insight into the molecular changes accompanying the earliest Cm response to cardiac injury. We identified a border-zone Cm state by 12 hpCI enriched for genes associated with the developing heart tube, neural crest, cell migration, and the injury-response marker *nppb*. Li et al. also identified an *nppb*-expressing border-zone CM state with evidence of dedifferentiation 12 hours after ventricular amputation^29^, suggesting that these populations may represent related early responses to cardiac injury. At later stages of regeneration, *sox10* and other components of embryonic NC-associated programs are re-expressed in regenerating myocardium^21,23–26^. Our findings place NC-associated transcription earlier in the regenerative response, suggesting the later NC signature represents persistence or amplification of a program initiated soon after injury. Importantly, the early injury border zone state combines cardiac developmental programs associated with Cm dedifferentiation with NC and migratory programs. The timing and localization of this state coincide with the rapid recruitment of lineage-labeled NC-Cms to the injury border, consistent with the idea that NC-Cms contribute to this early population and reactivate aspects of their embryonic NC program in response to injury. However, the spatial transcriptomic data alone cannot establish developmental ancestry or demonstrate that the early and later NC-associated states represent a continuous population.

The transcriptional features of the early border-zone state also suggest a program consistent with cellular remodeling and movement within the injured myocardium. Cluster 8 is enriched for *krt8* and *krt18a.1*, together with genes associated with integrin and Rho GTPase signaling, pathways that regulate cytoskeletal organization, cell-matrix interactions, adhesion, and migration of NC^43,47–50^. This molecular profile aligns with our live imaging showing NC-lineage cells moving within the border zone and injured tissue. The keratin intermediate filament genes *krt8* and *krt18a.1* are also highly expressed in migrating NC cells during ocular development and upregulated during cornea regeneration in zebrafish^43^. These observations raise the possibility that NC-Cms may retain access to components of an embryonic migratory program. Reactivation of such a program could facilitate the cytoskeletal and adhesive changes required for Cms to reposition at the injury border to initiate cardiac regeneration.

Individual genes within the cluster 8 signature further connect this early state to known features of the cardiac injury response. For example, *ankrd1a*, expressed in cluster 8 as early as 12 hpCI, was previously described as an early marker of activated border zone Cms following CI in zebrafish^44,51^ and an early mechanical stress-response gene in a murine model of myocardial infarction^52^. Loss of *ankrd1a* did not impair cardiac regeneration^44^, suggesting that *ankrd1a* may function as a marker and modulator of the border zone response. Likewise, *serpine1* provides a complementary link to the injured tissue environment. *serpine1* is strongly induced early in the injured endocardium and contributes to endocardial proliferation as well as later Cm proliferation^53^. Thus, enrichment of *serpine1* within the cluster 8 region may reflect signaling between border-zone Cms and the adjacent endocardium, or partial capture of endocardial-associated transcription within this spatially complex compartment. Together, these findings suggest that the early border-zone state is embedded within a broader injury-response environment characterized by Cm dedifferentiation and remodeling, together with activation of the adjacent endocardium^53^.

Several limitations of this study are worth noting. First, our NC-Cm ablation experiments were performed during embryogenesis. Thus, we cannot exclude the possibility that the aberrant trabeculation patterning caused by developmental NC-Cm loss may contribute to the impaired adult regenerative response. However, Sande-Melón et al. independently showed that selective ablation of adult *sox10*-expressing ventricular Cms before injury also impaired cardiac regeneration^23^, arguing that aberrant trabeculation patterning alone is unlikely to account for the impaired regeneration phenotype. Whether these adult *sox10*-expressing Cms correspond directly to embryonic NC-Cms remains unresolved. Second, although the timing, localization, and transcriptional profile of cluster 8 overlap with the early NC-Cm response, the spatial transcriptomic dataset does not directly establish the developmental ancestry of cells within this state. Thus, cluster 8 could contain NC-Cms, Md-Cms that acquire a related transcriptional program after injury, or contributions from both lineages. Third, our data do not establish that NC-Cms directly signal to neighboring Md-Cms or identify the pathways responsible for NC-Cm recruitment. Finally, the spatial dataset incompletely resolved several non-myocardial populations, including immune and endocardial cells, likely reflecting limitations in transcript capture, segmentation, and representation of less abundant cell types.

Taken together, our findings suggest that developmental origin may influence how individual Cms respond to adult cardiac injury. NC-Cms are rapidly recruited to the injury border, remain associated with regenerating tissue, and spatially coincide with an early Cm state characterized by developmental, NC-associated, migratory, and remodeling programs. Although the present data do not establish that this state is restricted to NC-Cms, they support a model in which developmental history contributes to the timing and molecular route by which Cms acquire regeneration competence. The most direct next steps will be to connect the early border-zone transcriptional state to developmental lineage at single-cell resolution and to determine whether selective perturbation of NC-Cms at the time of injury alters the subsequent regenerative response of Md-CMs. These studies would clarify whether the early NC-Cm response represents a lineage-specific component of a broader mechanism that propagates regeneration competence through the injured myocardium.

## Resource Availability

### Lead Contact

Further information and requests for resources and reagents should be directed to Dr. Martin Tristani-Firouzi.

### Material Availability

Zebrafish lines used and generated in this study can be requested from the lead contact.

### Data Availability

Data supporting these findings are available from the corresponding author upon reasonable request. This article does not report original code.

## Supporting information

Movie legend/descriptions

## Acknowledgements

This work was supported by funding from the National Institute of Health Eunice Kennedy Shriver National Institute of Child Health and Human Development under award T32HD007491, and the National Institute of Health National Heart, Lung, and Blood Institute under awards R01HL146854, UM1HL098160, and U01HL153007.

## Author Contributions

JW – Conceptualization, Methodology, Investigation, Formal Analysis, Visualization, Writing (Original Draft), Writing (Review and Editing); CH – Conceptualization, Methodology, Writing (Review and Editing); A.S. – Methodology; JG – Supervision, Writing (Review and Editing); HJY – Conceptualization, Investigation, Supervision, Funding Acquisition, Resources, Project Administration; MT-F – Conceptualization, Investigation, Supervision, Funding Acquisition, Resources, Project Administration, Writing (Review and Editing).

## Declaration of Interests

The authors declare no competing interests.

## Materials and Methods

### Zebrafish husbandry

Zebrafish were housed and procedures performed in compliance with University of Utah IACUC ethical standards under approved protocols 21-04011 and 00001776. Male and female zebrafish between 3-8 months post fertilization were used in this study.

### Zebrafish transgenic lines used

| Designation | Genotype | Zfin reference |
|---|---|---|
| *ubb*:Zebrabow;<br>*sox10*:CreERT2 | *Tg(ubb:LOX2272-LOXP-Tomato-LOX2272-Cerulean-LOXP-YFP)*;<br>*Tg(sox10*:CreERT2) | a131Tg<br>el777Tg |
| Cm:KS | *Tg(myl7:LOXP-EGFP-LOXP-TagRFP-2A-NTR)* | zy62Tg |
| *sox10*:Cre | *Tg(sox10:Cre,cryaa:DsRed)* | zy70Tg |
| bCm:KS | *Tg(myl7*:loxp-BFP-STOP-loxp-mCherry-epNTR) | zj6Tg |
| tp1:d2GFP | *Tg(EPV.TP1-Mmu.Hbb:d2GFP)* | mw43Tg |

The *ubb*:Zebrabow (Zfin a131Tg) ;*sox10*:CreERT2 (el777Tg) line was a gift from the Smeeton lab at Columbia University^33^.

### Generation of transgenic line

The *myl7*:loxp-BFP-STOP-loxp-mCherry-epNTR transgenic construct and zebrafish line were generated by the Gagnon lab using Gibson Assembly, using a *myl7* promoter-containing Tol2 backbone plasmid generated by the lab. The loxP-BFP-STOP-loxP-mCherry sequence was obtained from the Addgene plasmid repository (Addgene #108456). The zebrafish-optimized nitroreductase (epNTR) sequence was obtained from the Addgene plasmid repository (Addgene #62213).

The resulting construct was co-injected with Tol2 mRNA into wild-type zebrafish embryos at the 1-2 cell stage. Embryos were grown to adulthood and screened for germline transmission of the transgene.

### Transgenic line drug manipulation

To ablate NC-Cms in Cm:KS;*sox10*:Cre embryos, fresh MTZ medium was prepared immediately before use. MTZ (Sigma M1547) was suspended in DMSO (Sigma D8418) at 1M, and further diluted in E3 embryo medium to 5 mM. Control DMSO E3 embryo medium was prepared at 0.5% concentration. Embryos were incubated in MTZ or DMSO E3 embryo medium from 30-48 hpf in the dark^20^.

Stock solution of 4-OHT (Sigma SML1666) was prepared 10 mM in DMSO and stored at - 20°C. To induce recombination in *ubb*:Zebrabow;*sox10*:CreERT2 embryos, 4-OHT was diluted to 1-10 µM in E3 embryo medium. Embryos were incubated in 4-OHT E3 medium from 6-24 hpf.

### Zebrafish ventricular cryoinjury/sham injury

Adult zebrafish were anesthetized in 0.016% tricaine methanylsulfonate (MS-222) until unresponsive. The pericardial cavity was opened with microdissection shears, exposing the heart. For cryoinjury, a copper probe cooled in liquid nitrogen was touched to the ventricle apex until thawed. For sham injury, a room temperature copper probe was touched to the ventricle for ∼5 seconds. After surgery, each zebrafish was transferred into fresh system water and revived by blowing water over the gills with a pipette^31,54^.

### Live imaging of zebrafish ventricular slice culture ex vivo

Zebrafish were anesthetized in a high dose of tricaine methanylsulfonate until unresponsive. Hearts were then extracted, prepared, and mounted in agarose as previously described^34^. Each agarose block was sectioned on a Leica VT 1200S vibratome (Trim = 200 µm, Velocity= 1mm/s, Amplitude = 1 mm, Frequency = 85 Hz)^34^.

For imaging, agarose was removed and sections were laid on a glass-bottom petri dish, then flooded with agarose mount. Agarose was covered with fresh Culture Medium. Slices were imaged via Leica SP8 and Nikon AX.

For time lapse imaging, temperature of the sections was maintained at 28°C with high humidity to prevent samples from drying out.

Still and time-lapse confocal images were processed in ImageJ. Brightness and contrast of each channel were adjusted to maximize clarity. Maximum Intensity Z-projections were used in generation of figures and time-lapse movies. Time lapse movies were corrected for drift using ImageJ plugin FIA Fluorescence Image Aligner^55^.

### Histology and Scar area calculation

For AFOG staining, zebrafish at 30dpCI or 30dpSI were anesthetized with a high dose of tricaine methanylsulfonate (MS-222) until unresponsive. Hearts were extracted and incubated in 50% KCl (Sigma P3911) until beating stopped. Hearts were then fixed in 4% paraformaldehyde (Thermo 28906) in 1X PBS overnight under agitation, and subsequently incubated in 30% sucrose in 1X PBS overnight at 4°C to cryopreserve. Each heart was embedded in OCT medium and frozen at -80°C. Blocks were brought to -20°C and sectioned at 10 µm. Slides were then stained vis AFOG as previously described^56^. Slides were imaged via Zeiss Axio Scan.Z1 Slide Scanner.

Scar area of each heart was quantified using ImageJ Color Threshold to distinguish collagen rich (blue), fibrin (red) and healthy myocardium (orange)^57^. Scar percentage was calculated in each section, and average scar percentage was calculated per heart. Statistics were performed in R, using 2-way ANOVA on the average scar percentage per heart.

### Visium HD 3’ Spatial Transcriptomics

Zebrafish were anesthetized in a high dose of tricaine methanylsolfonate, and hearts were extracted into Relaxation Buffer (20 mM BDM [Sigma B0753], Leibovitz’s L-15 medium pre-supplemented with Glutamax [Gibco 31415029]) until beating ceased^34^. The tissue was then fresh-frozen, sectioned, and H&E stained as described in the Visium HD 3’ Fresh Frozen Tissue Preparation Handbook (CG000804, Revision B). Tissue sections were then imaged according to the Visium HD Spatial Applications Imaging Guidelines (CG000688). The Visium HD 3’ Spatial Gene Expression Reagent Kits User Guide was followed for library preparation and sequencing (CG000805). Sequencing data was aligned to *Danio rerio* genome GRCz11 (with TagRFP-mNTR and eGFP transgenes added), and segmentation was done using Space Ranger. Space Ranger outputs were further analyzed in Loupe Browser Version 9.1.0 and Seurat Version 5.5.1 using the standard pipeline^58^. Cluster marker genes were identified vis with the FindAllMarkers function, differential expression between time point samples was performed using the FindMarkers function. Expression dotplots were generated using the Seurat DotPlot function. Spatial gene expression figures were generated using Loupe Browser Version 9.1.0.

### Gene set enrichment analysis

Single cell expression analysis was performed in Seurat Version 5.5.1 using the standard pipeline. Genes with a log2 fold change > 1 and Bonferroni adjusted p-value < 0.05 were selected for further gene set enrichment analysis via Pathway, Network and Gene-set Enrichment Analysis (PANGEA)^59,60^. To compare against mammalian GO term and expression annotations, selected zebrafish genes were converted to mouse orthologs using the R Bioconductor orthogene package^61^.

## Abbreviations

NC: Neural Crest
Cm: Cardiomyocyte
NC-Cm: Neural Crest-derived Cardiomyocyte
Md-Cm: Mesoderm-derived Cardiomyocyte
Cm:KS: Cardiomyocyte Killswitch zebrafish transgene (*myl7*:loxp-eGFP-STOP-loxp-RFP-2A-mNTR)
NC-Cm^ab^: Neural Crest-derived Cardiomyocyte-ablated fish
CI: Cryoinjury
SI: Sham Injury
hpCI: Hours post Cryoinjury
dpCI: Days post Cryoinjury
hpf: Hours post Fertilization
NTR: Nitroreductase
MTZ: Metronidazole
AFOG: Acid Fuchsin Orange G Stain 4-OHT 4-Hydroxytamoxifen

## Notes

### Competing Interest Statement

The authors have declared no competing interest.

## References

1. Albano, G.A., and Hackam, A.S. (2024). Repurposing development genes for axonal regeneration following injury: Examining the roles of Wnt signaling. Frontiers in cell and developmental biology 12, 1417928.

2. Suzuki, N., and Ochi, H. (2020). Regeneration enhancers: A clue to reactivation of developmental genes. Development, growth & differentiation 62, 343–354.

3. Lin, B., Coleman, J.H., Peterson, J.N., Zunitch, M.J., Jang, W., Herrick, D.B., and Schwob, J.E. (2017). Injury induces endogenous reprogramming and dedifferentiation of neuronal progenitors to multipotency. Cell Stem Cell 21, 761–774. e765.

4. Constanty, F., Wu, B., Wei, K.-H., Lin, I.-T., Dallmann, J., Guenther, S., Lautenschlaeger, T., Priya, R., Lai, S.-L., and Stainier, D.Y. (2025). Border-zone cardiomyocytes and macrophages regulate extracellular matrix remodeling to promote cardiomyocyte protrusion during cardiac regeneration. Nature Communications 16, 3823.

5. de Preux Charles, A.-S., Bise, T., Baier, F., Marro, J., and Jaźwińska, A. (2016). Distinct effects of inflammation on preconditioning and regeneration of the adult zebrafish heart. Open biology 6.

6. Fang, Y., Lai, K.S., She, P., Sun, J., Tao, W., and Zhong, T.P. (2020). Tbx20 induction promotes zebrafish heart regeneration by inducing cardiomyocyte dedifferentiation and endocardial expansion. Frontiers in Cell and Developmental Biology 8, 738.

7. Forman-Rubinsky, R., Feng, W., Schlegel, B.T., Paul, A., Zuppo, D., Kedziora, K., Beer-Stolz, D., Watkins, S., Rajasundaram, D., and Li, G. (2024). Cited4a limits cardiomyocyte dedifferentiation and proliferation during zebrafish heart regeneration. bioRxiv, 2024.2012. 2005.626917.

8. González-Rosa, J.M., Martín, V., Peralta, M., Torres, M., and Mercader, N. (2011). Extensive scar formation and regression during heart regeneration after cryoinjury in zebrafish. Development 138, 1663–1674.

9. Hu, B., Lelek, S., Spanjaard, B., El-Sammak, H., Simões, M.G., Mintcheva, J., Aliee, H., Schäfer, R., Meyer, A.M., and Theis, F. (2022). Origin and function of activated fibroblast states during zebrafish heart regeneration. Nature genetics 54, 1227–1237.

10. Jopling, C., Sleep, E., Raya, M., Martí, M., Raya, A., and Belmonte, J.C.I. (2010). Zebrafish heart regeneration occurs by cardiomyocyte dedifferentiation and proliferation. Nature 464, 606–609. 10.1038/nature08899.

11. Kalvaitytė-Repečkė, M., Gabrilavičiūtė, S., Kvederavičiūtė, K., Burg, L., Bakūnaitė, E., Poss, K.D., and Balciunas, D. (2025). Epicardial Tcf21 facilitates cardiomyocyte dedifferentiation and heart regeneration in zebrafish. bioRxiv, 2025.2005. 2015.654216.

12. Kikuchi, K., Holdway, J.E., Werdich, A.A., Anderson, R.M., Fang, Y., Egnaczyk, G.F., Evans, T., Macrae, C.A., Stainier, D.Y.R., and Poss, K.D. (2010). Primary contribution to zebrafish heart regeneration by gata4+ cardiomyocytes. Nature 464, 601–605. 10.1038/nature08804.

13. Lai, S.-L., Marín-Juez, R., Moura, P.L., Kuenne, C., Lai, J.K.H., Tsedeke, A.T., Guenther, S., Looso, M., and Stainier, D.Y. (2017). Reciprocal analyses in zebrafish and medaka reveal that harnessing the immune response promotes cardiac regeneration. elife *6*, e25605.

14. Lepilina, A., Coon, A.N., Kikuchi, K., Holdway, J.E., Roberts, R.W., Burns, C.G., and Poss, K.D. (2006). A dynamic epicardial injury response supports progenitor cell activity during zebrafish heart regeneration. Cell 127, 607–619.

15. Simões, F.C., Cahill, T.J., Kenyon, A., Gavriouchkina, D., Vieira, J.M., Sun, X., Pezzolla, D., Ravaud, C., Masmanian, E., Weinberger, M., et al. (2020). Macrophages directly contribute collagen to scar formation during zebrafish heart regeneration and mouse heart repair. Nature Communications 11. 10.1038/s41467-019-14263-2.

16. Tsedeke, A.T., Allanki, S., Gentile, A., Jimenez-Amilburu, V., Rasouli, S.J., Guenther, S., Lai, S.-L., Stainier, D.Y., and Marín-Juez, R. (2021). Cardiomyocyte heterogeneity during zebrafish development and regeneration. Developmental Biology 476, 259–271.

17. Bertozzi, A., Wu, C.-C., Hans, S., Brand, M., and Weidinger, G. (2022). Wnt/β-catenin signaling acts cell-autonomously to promote cardiomyocyte regeneration in the zebrafish heart. Developmental biology 481, 226–237.

18. Sande-Melon, M., Marques, I.J., Galardi-Castilla, M., Langa, X., Pérez-López, M., Botos, M.-A., Sanchez-Iranzo, H., Guzmán-Martínez, G., Francisco, D.M.F., and Pavlinic, D. (2019). Adult sox10+ cardiomyocytes contribute to myocardial regeneration in the zebrafish. Cell reports 29, 1041–1054. e1045.

19. Cavanaugh, A.M., Huang, J., and Chen, J.-N. (2015). Two developmentally distinct populations of neural crest cells contribute to the zebrafish heart. Developmental biology 404, 103–112.

20. Abdul-Wajid, S., Demarest, B.L., and Yost, H.J. (2018). Loss of embryonic neural crest cardiomyocytes causes adult hypertrophic cardiomyopathy. bioRxiv, 270652.

21. Tang, W., Martik, M.L., Li, Y., and Bronner, M.E. (2019). Cardiac neural crest contributes to cardiomyocytes in amniotes and heart regeneration in zebrafish. eLife 8. 10.7554/elife.47929.

22. Tamura, Y., Sano, M., Nakamura, H., Ito, K., Sato, Y., Shinmura, K., Ieda, M., Fujita, J., Kurosawa, H., and Ogawa, S. (2016). Neural crest-derived resident cardiac cells contribute to the restoration of adrenergic function of transplanted heart in rodent. Cardiovascular research 109, 350–357.

23. Sande-Melón, M., Marques, I.J., Galardi-Castilla, M., Langa, X., Pérez-López, M., Botos, M.A., Sánchez-Iranzo, H., Guzmán-Martínez, G., Ferreira Francisco, D.M., Pavlinic, D., et al. (2019). Adult sox10 ^+^ Cardiomyocytes Contribute to Myocardial Regeneration in the Zebrafish. Cell Rep 29, 1041–1054.e1045. 10.1016/j.celrep.2019.09.041.

24. Dhillon-Richardson, R.M., Haugan, A.K., Lyons, L.W., McKenna, J.K., Bronner, M.E., and Martik, M.L. (2025). Reactivation of an embryonic cardiac neural crest transcriptional profile during zebrafish heart regeneration. Proc Natl Acad Sci U S A 122, e2423697122. 10.1073/pnas.2423697122.

25. George, R.M., Maldonado-Velez, G., and Firulli, A.B. (2020). The heart of the neural crest: cardiac neural crest cells in development and regeneration. Development 147. 10.1242/dev.188706.

26. Boskovic, S., Novkovic, M., Milicevic, A., Milosevic, E., Jasnic, J., Milovanovic, M., and Kojic, S. (2026). ankrd1a is consistently upregulated in cardiomyocytes bordering the injury or scar area and affects their dedifferentiation during zebrafish heart regeneration. Cells Dev 186, 204082. 10.1016/j.cdev.2026.204082.

27. Kalvaitytė-Repečkė, M., Gabrilavičiūtė, S., Kvederavičiūtė, K., Burg, L., Bakūnaitė, E., Poss, K.D., and Balciunas, D. (2025). Epicardial Tcf21 facilitates cardiomyocyte dedifferentiation and heart regeneration in zebrafish. Developmental biology.

28. Forman-Rubinsky, R., Paul, A., Feng, W., Schlegel, B.T., Zuppo, D.A., Kedziora, K., Stoltz, D.B., Watkins, S.C., Rajasundaram, D., and Li, G. (2025). Cited4a limits cardiomyocyte dedifferentiation and proliferation during zebrafish heart regeneration. Development 152, dev204659.

29. Li, L., Lu, M., Guo, L., Zhang, X., Liu, Q., Zhang, M., Gao, J., Xu, M., Lu, Y., and Zhang, F. (2025). An organ-wide spatiotemporal transcriptomic and cellular atlas of the regenerating zebrafish heart. Nature Communications 16, 3716.

30. Chablais, F., Veit, J., Rainer, G., and Jaźwińska, A. (2011). The zebrafish heart regenerates after cryoinjury-induced myocardial infarction. BMC developmental biology 11, 1–13.

31. González-Rosa, J.M., and Mercader, N. (2012). Cryoinjury as a myocardial infarction model for the study of cardiac regeneration in the zebrafish. Nature protocols 7, 782–788.

32. Pan, Y.A., Freundlich, T., Weissman, T.A., Schoppik, D., Wang, X.C., Zimmerman, S., Ciruna, B., Sanes, J.R., Lichtman, J.W., and Schier, A.F. (2013). Zebrabow: multispectral cell labeling for cell tracing and lineage analysis in zebrafish. Development 140, 2835–2846. 10.1242/dev.094631.

33. Rochard, L.J., Ling, I.T., Kong, Y., and Liao, E.C. (2015). Visualization of chondrocyte intercalation and directional proliferation via zebrabow clonal cell analysis in the embryonic Meckel’s cartilage. JoVE (Journal of Visualized Experiments), e52935.

34. Honkoop, H., Nguyen, P.D., Van Der Velden, V.E.M., Sonnen, K.F., and Bakkers, J. (2021). Live imaging of adult zebrafish cardiomyocyte proliferation *ex vivo*. Development 148. 10.1242/dev.199740.

35. Raya, A., Koth, C.M., Büscher, D., Kawakami, Y., Itoh, T., Raya, R.M., Sternik, G., Tsai, H.-J., Rodríguez-Esteban, C., and Izpisúa-Belmonte, J.C. (2003). Activation of Notch signaling pathway precedes heart regeneration in zebrafish. Proceedings of the National Academy of Sciences 100, 11889–11895.

36. Zhao, L., Borikova, A.L., Ben-Yair, R., Guner-Ataman, B., MacRae, C.A., Lee, R.T., Burns, C.G., and Burns, C.E. (2014). Notch signaling regulates cardiomyocyte proliferation during zebrafish heart regeneration. Proceedings of the National Academy of Sciences 111, 1403–1408.

37. Zhao, L., Ben-Yair, R., Burns, C.E., and Burns, C.G. (2019). Endocardial Notch signaling promotes cardiomyocyte proliferation in the regenerating zebrafish heart through Wnt pathway antagonism. Cell reports 26, 546–554. e545.

38. Clark, B.S., Cui, S., Miesfeld, J.B., Klezovitch, O., Vasioukhin, V., and Link, B.A. (2012). Loss of Llgl1 in retinal neuroepithelia reveals links between apical domain size, Notch activity and neurogenesis. Development 139, 1599–1610.

39. Bell, K.S., Ko, S., Ali, S., Bognar, B., Khmelkov, M., Rau, N., Peng, O.K., Eyuboglu, M., Paine, J., and Tong, A. (2025). Tissue-specific fluorescent protein turnover in free-moving flies. Insects 16, 583.

40. He, L., Binari, R., Huang, J., Falo-Sanjuan, J., and Perrimon, N. (2019). In vivo study of gene expression with an enhanced dual-color fluorescent transcriptional timer. Elife 8, e46181.

41. Merzlyak, E.M., Goedhart, J., Shcherbo, D., Bulina, M.E., Shcheglov, A.S., Fradkov, A.F., Gaintzeva, A., Lukyanov, K.A., Lukyanov, S., and Gadella, T.W. (2007). Bright monomeric red fluorescent protein with an extended fluorescence lifetime. Nature methods 4, 555–557.

42. Corish, P., and Tyler-Smith, C. (1999). Attenuation of green fluorescent protein half-life in mammalian cells. Protein engineering 12, 1035–1040.

43. Williams, A.L., and Bohnsack, B.L. (2024). Keratin 8/18a. 1 expression influences embryonic neural crest cell dynamics and contributes to postnatal corneal regeneration in zebrafish. Cells 13, 1473.

44. Boskovic, S., Novkovic, M., Milicevic, A., Milosevic, E., Jasnic, J., Milovanovic, M., and Kojic, S. (2026). ankrd1a is consistently upregulated in cardiomyocytes bordering the injury or scar area and affects their dedifferentiation during zebrafish heart regeneration. Cells & Development, 204082.

45. Yu, Y., Yang, H., Li, Q., Ding, N., Gao, J., Qiao, G., Feng, J., Zhang, X., Wu, J., and Yu, Y. (2023). Stress-enhanced cardiac lncRNA Morrbid protects hearts from acute myocardial infarction. JCI insight 8, e165568.

46. Abdul-Wajid, S., Demarest, B.L., and Yost, H.J. (2018). Loss of embryonic neural crest derived cardiomyocytes causes adult onset hypertrophic cardiomyopathy in zebrafish. Nat Commun 9, 4603. 10.1038/s41467-018-07054-8.

47. Chastney, M.R., Kaivola, J., Leppänen, V.-M., and Ivaska, J. (2025). The role and regulation of integrins in cell migration and invasion. Nature Reviews Molecular Cell Biology 26, 147–167.

48. Strachan, L.R., and Condic, M.L. (2004). Cranial neural crest recycle surface integrins in a substratum-dependent manner to promote rapid motility. The Journal of cell biology 167, 545–554.

49. Fort, P., and Théveneau, E. (2014). PleiotRHOpic: Rho pathways are essential for all stages of Neural Crest development. Small GTPases 5, e27975.

50. Kirby, M.L., and Hutson, M.R. (2010). Factors controlling cardiac neural crest cell migration. Cell Adhesion & Migration 4, 609–621. 10.4161/cam.4.4.13489.

51. Boskovic, S., Juez, R.M., Stamenkovic, N., Radojkovic, D., Stainier, D.Y., and Kojic, S. (2021). The stress responsive gene ankrd1a is dynamically regulated during skeletal muscle development and upregulated following cardiac injury in border zone cardiomyocytes in adult zebrafish. Gene 792, 145725.

52. Yamada, S., Ko, T., Hatsuse, S., Nomura, S., Zhang, B., Dai, Z., Inoue, S., Kubota, M., Sawami, K., and Yamada, T. (2022). Spatiotemporal transcriptome analysis reveals critical roles for mechano-sensing genes at the border zone in remodeling after myocardial infarction. Nature Cardiovascular Research 1, 1072–1083.

53. Münch, J., Grivas, D., González-Rajal, Á., Torregrosa-Carrión, R., and de la Pompa, J.L. (2017). Notch signalling restricts inflammation and serpine1 expression in the dynamic endocardium of the regenerating zebrafish heart. Development 144, 1425–1440.

54. Marques, I.J., Sanz-Morejon, A., and Mercader, N. (2020). Ventricular cryoinjury as a model to study heart regeneration in zebrafish. In Cardiac Regeneration: Methods and Protocols, (Springer), pp. 51–62.

55. Wang, K. (2026). FIA: Fluorescence Image Aligner - Robust Motion Correction for ImageJ/Fiji. Zenodo.

56. Wei, K.-H., Lin, I.-T., Chowdhury, K., Lim, K.L., Liu, K.-T., Ko, T.-M., Chang, Y.-M., Yang, K.-C., and Lai, S.-L. (2023). Comparative single-cell profiling reveals distinct cardiac resident macrophages essential for zebrafish heart regeneration. Elife 12, e84679.

57. Schindelin, J., Arganda-Carreras, I., Frise, E., Kaynig, V., Longair, M., Pietzsch, T., Preibisch, S., Rueden, C., Saalfeld, S., and Schmid, B. (2012). Fiji: an open-source platform for biological-image analysis. Nature methods 9, 676–682.

58. Hao, Y., Stuart, T., Kowalski, M.H., Choudhary, S., Hoffman, P., Hartman, A., Srivastava, A., Molla, G., Madad, S., and Fernandez-Granda, C. (2024). Dictionary learning for integrative, multimodal and scalable single-cell analysis. Nature biotechnology 42, 293–304.

59. Vinayagam, A., Hu, Y., Kulkarni, M., Roesel, C., Sopko, R., Mohr, S.E., and Perrimon, N. (2013). Protein complex–based analysis framework for high-throughput data sets. Science signaling 6, rs5–rs5.

60. Hu, Y., Comjean, A., Attrill, H., Antonazzo, G., Thurmond, J., Chen, W., Li, F., Chao, T., Mohr, S.E., and Brown, N.H. (2023). PANGEA: a new gene set enrichment tool for Drosophila and common research organisms. Nucleic Acids Research 51, W419–W426.

61. Schilder, B.M., Murphy, A.E., and Skene, N.G. (2026). orthogene: a Bioconductor package to easily map genes within and across hundreds of species. bioRxiv, 2026.2001. 2017.700094.

