## Supplemental Figures for "Neural crest-derived cardiomyocytes are rapidly activated following zebrafish heart injury and necessary for heart regeneration"

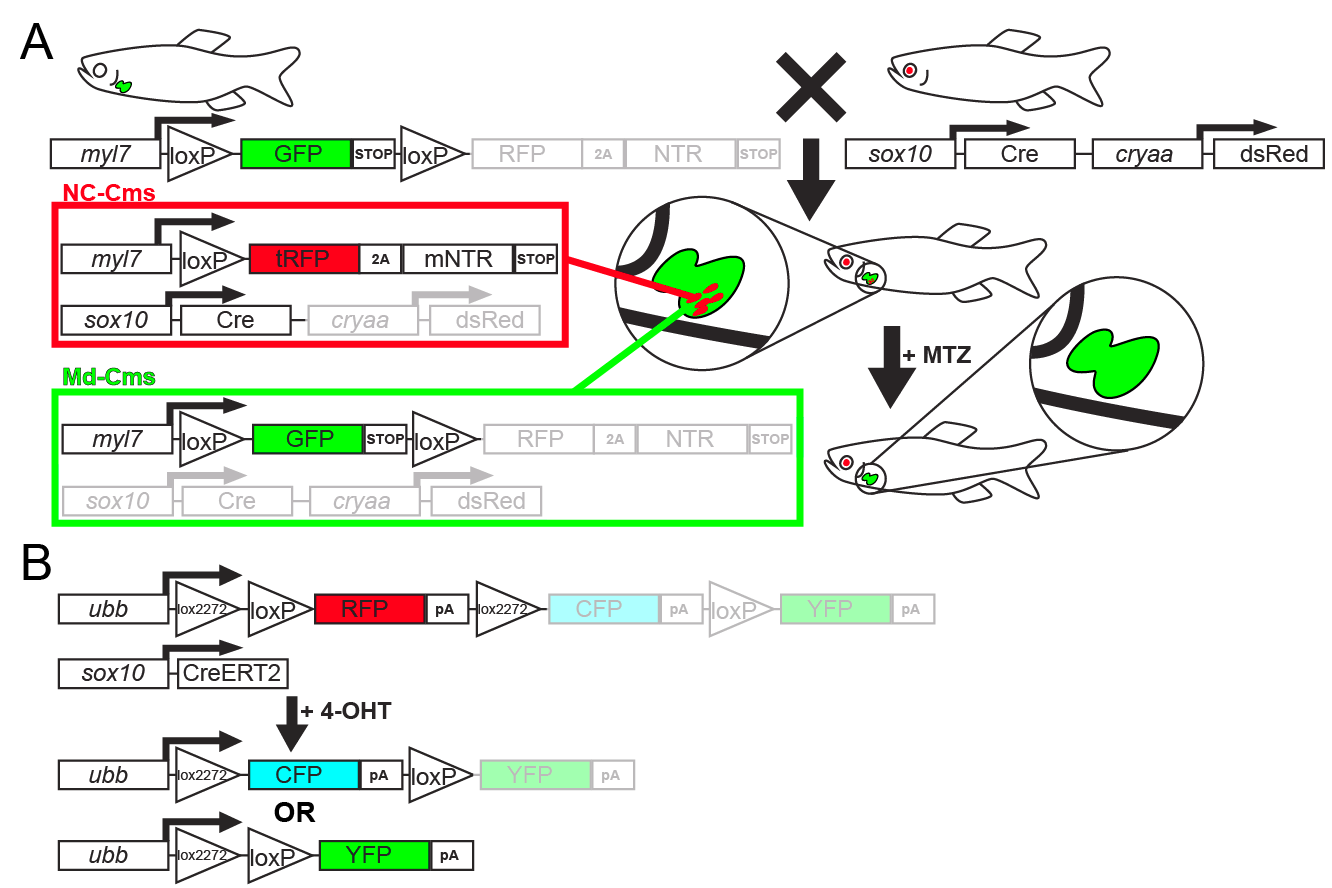

**Supplemental Figure 1. Schema of transgenic lines.** (A) Schematic of Cardiomyocyte Killswitch (*myl7*:loxp-GFP-STOP-loxp-RFP-2A-NTR-STOP) (Cm:KS) lines and activation in neural crest lineage. Cm:KS transgene is driven in *myl7*+ cardiomyocytes. Cre is driven in the *sox10*+ neural crest lineage, recombining the Cm:KS transgene (*myl7*:loxp-RFP-2A-NTR-STOP). This results in expression of GFP derivatives (eGFP or eBFP) in mesoderm-derived cardiomyocyte lineage, and RFP expression in the neural crest-derived cardiomyocyte lineage. NC-Cms are ablated after metronidazole exposure and reaction with nitroreductase. (B) Schematic of Zebrabow transgene and activation in neural crest lineage. Zebrabow transgene is driven ubiquitously by *ubb* promoter. The un-recombined transgene expresses RFP. Tamoxifen-inducible CreERT2 is driven by *sox10* in NC cells. Treatment with 4-OHT activates CreERT2, resulting in recombination of the Zebrabow transgene, resulting in CFP or YFP expression. The NC lineage is permanently recombined, driving expression of CFP or YFP.

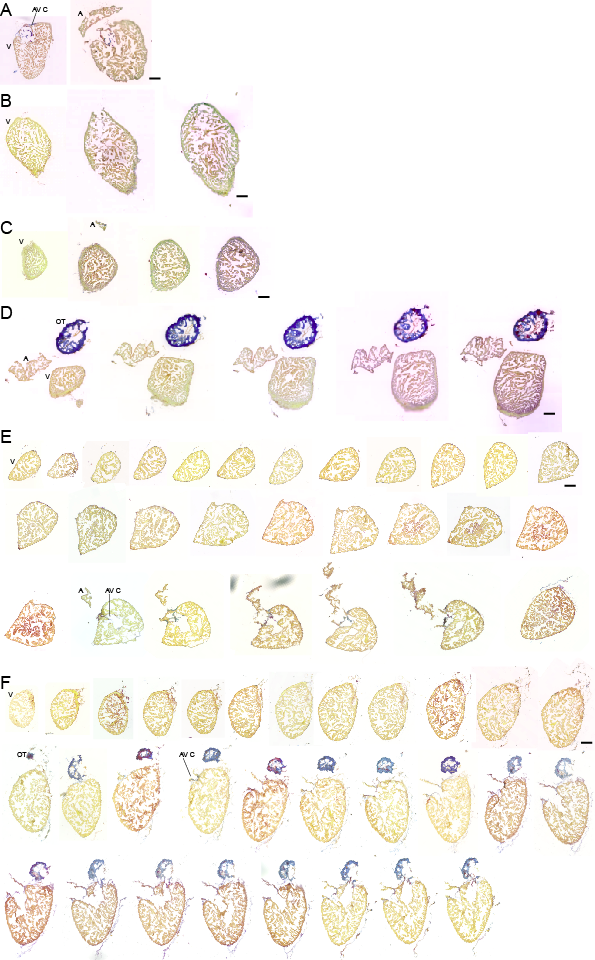

**Supplemental Figure 2. Sham DMSO 30dpSI.** AFOG-stained sections from individual heart replicates (A-F). Atria (A), Ventricles (V), outflow tracts (OT), Atrioventricular canals (AV C) labelled. Scale bars 100 μm.

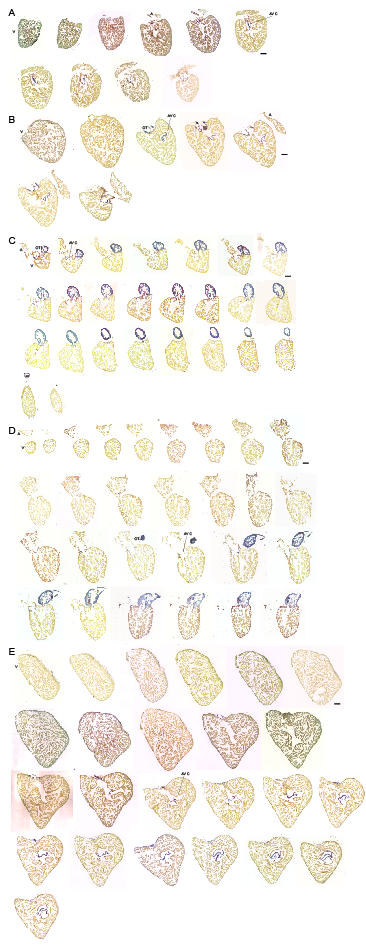

**Supplemental Figure 3. Sham MTZ 30dpSI.** AFOG-stained sections from individual heart replicates (A-E). Atria (A), Ventricles (V), outflow tracts (OT), Atrioventricular canals (AV C) labelled. Scale bars 100 μm.

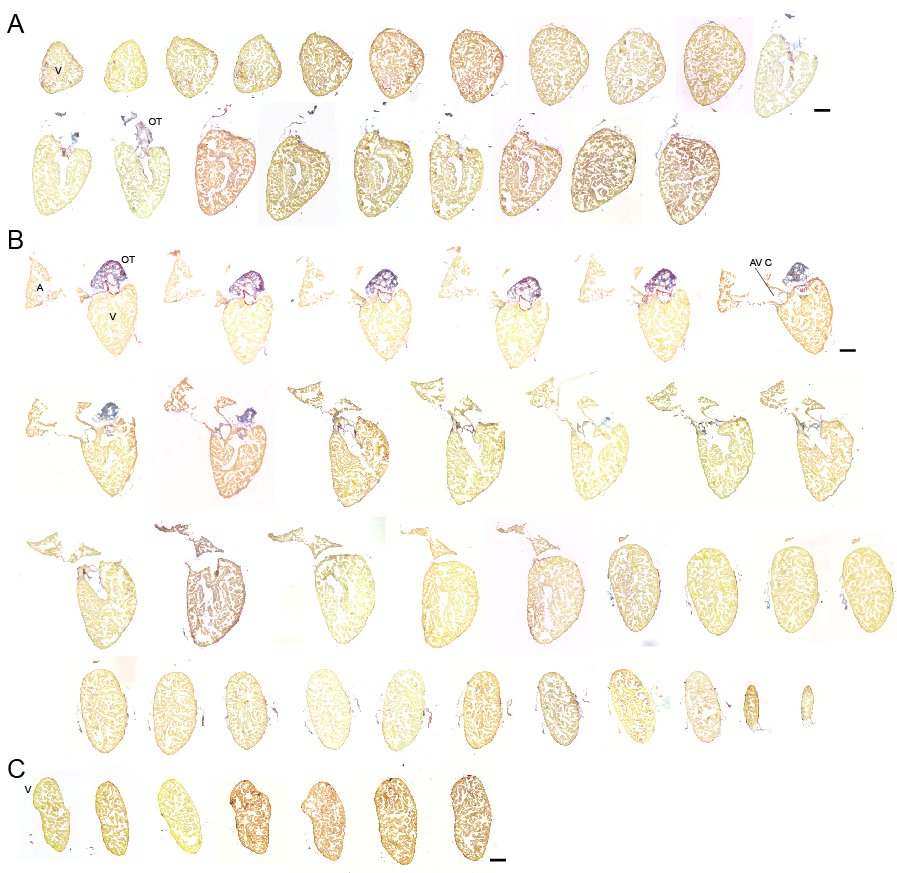

**Supplemental Figure 4. DMSO 30dpCI.** AFOG-stained sections from individual heart replicates (A-C). Atria (A), Ventricles (V), outflow tracts (OT), Atrioventricular canals (AV C) labelled. Scale bars 100 µm.

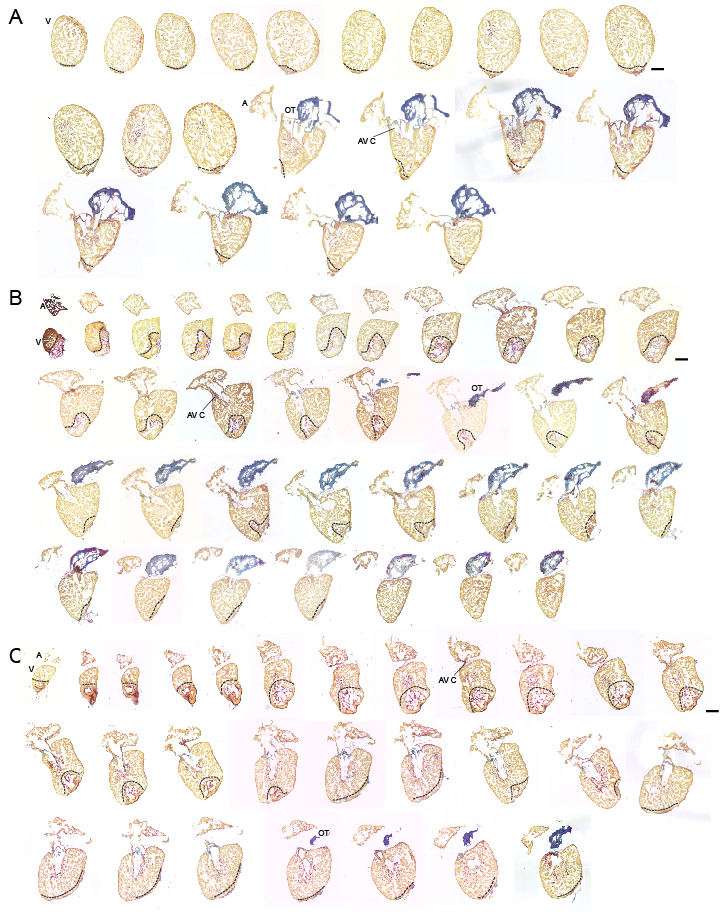

**Supplemental Figure 5. MTZ 30dpCI.** AFOG-stained sections from individual heart replicates (A-C). Atria (A), Ventricles (V), outflow tracts (OT), Atrioventricular canals (AV C) labelled. Dotted lines denote injury sites. Scale bars 100 µm.

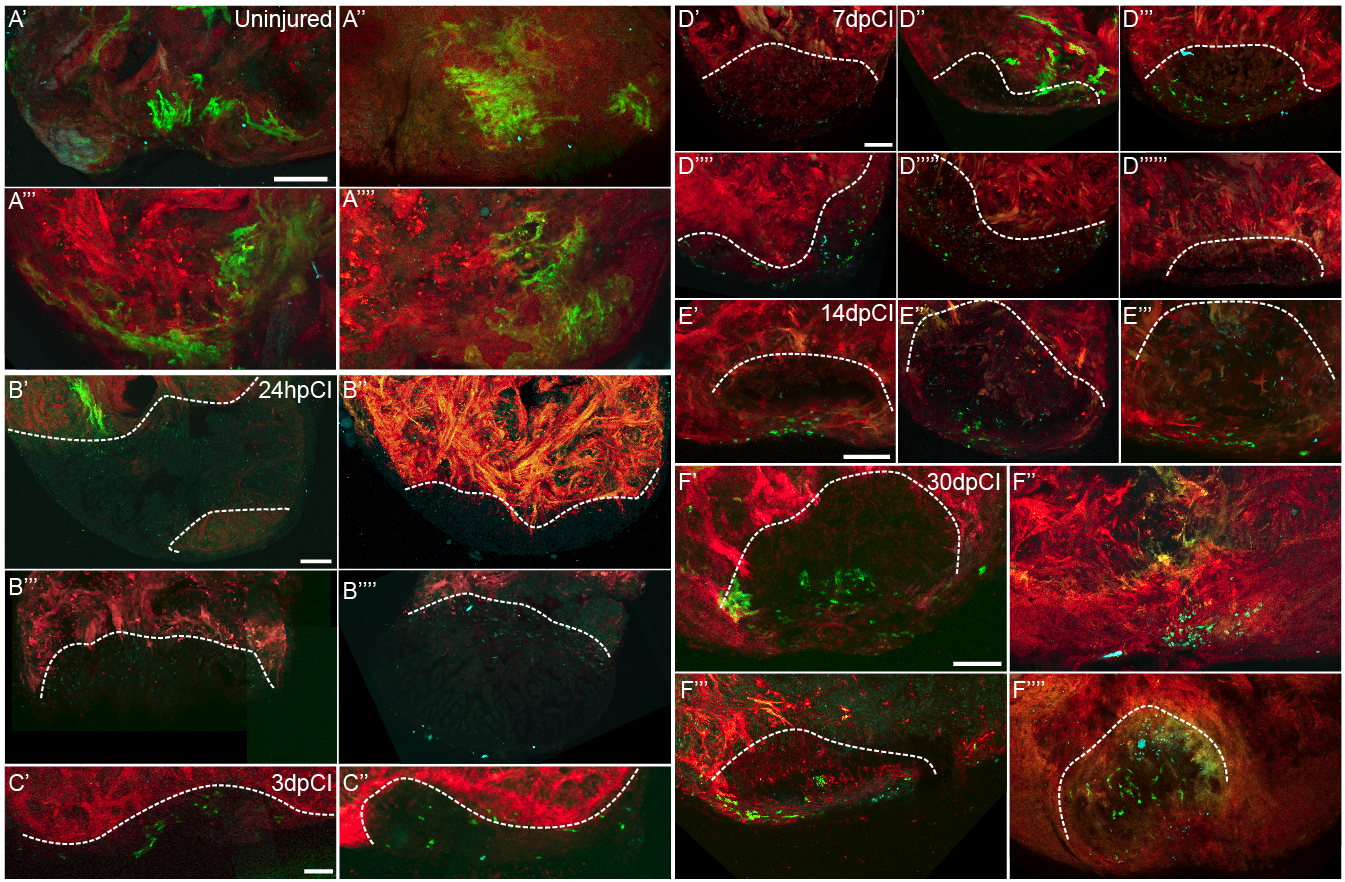

**Supplemental Figure 6. The NC lineage remains in the injury site throughout heart regeneration.** (A) Uninjured heart replicates. (B) 24hpCI heart replicates. (C) 3dpCI heart replicates. (D) 7dpCI heart replicates. (E) 14dpCI heart replicates. (F) 30dpCI heart replicates. Scale bars 100 µm. Dotted lines denote injury sites.

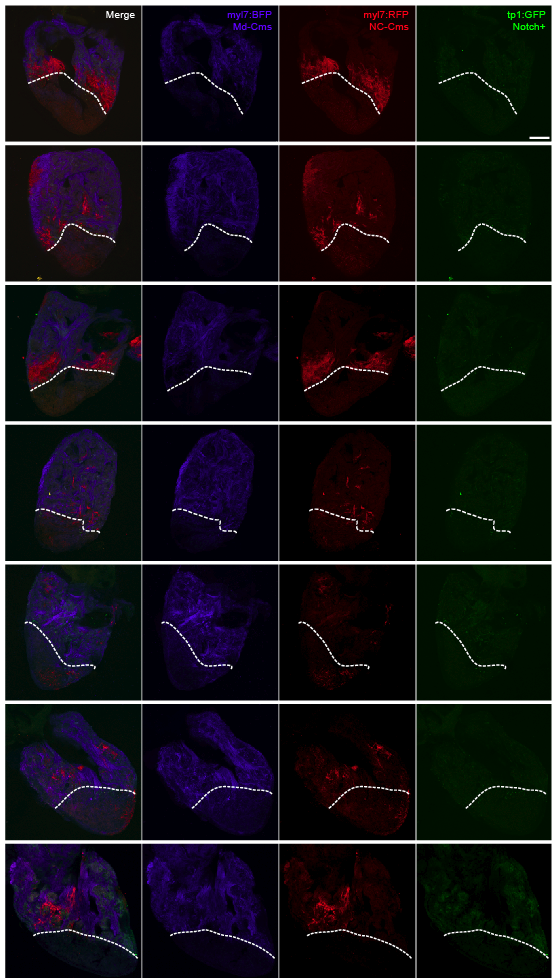

**Supplemental Figure 7. NC-Cms appear to localize near injury border at 18hpCI.** bCm:KS;*sox10*:Cre;tp1:d2GFP adult zebrafish ventricles at 18hpCI. RFP+ NC-Cms appear more likely to localize at injury border than NC-Cms. GFP+ notch-responsive cells also localize near injury border. Dotted line denotes injury border. Scale bar 200 µm.

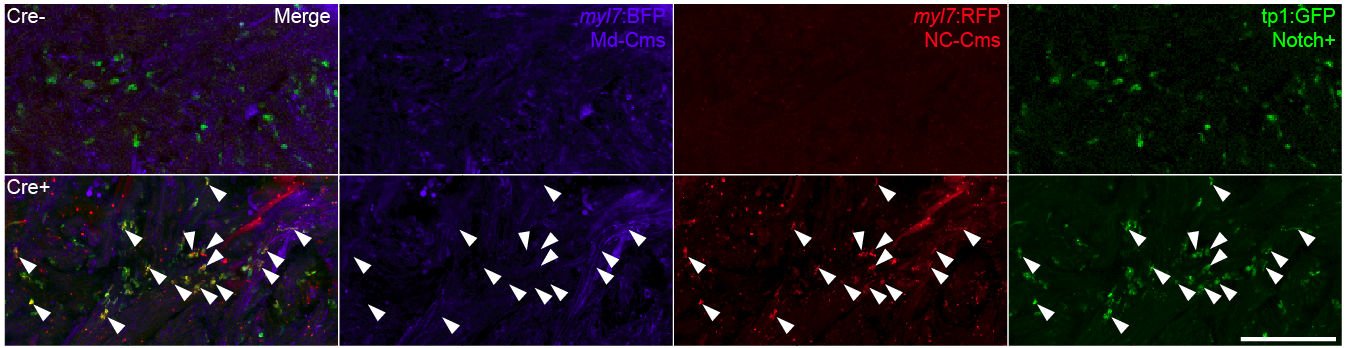

**Supplemental Figure 8. RFP+ NC-Cms are visible in the injury site of *sox10*:Cre+ bCm:KS hearts, but not *sox10*:Cre- at 18hpCI.** Notch-responsive (green) NC-Cms (red) (white arrowheads) are visible in the injury site of bCm:KS;sox10:Cre;tp1:d2GFP hearts at 18hpCI (bottom). Notch-responsive (green) cells are visible in bCm:KS;tp1:d2GFP siblings, but RFP+ cells are not at this timepoint (top).

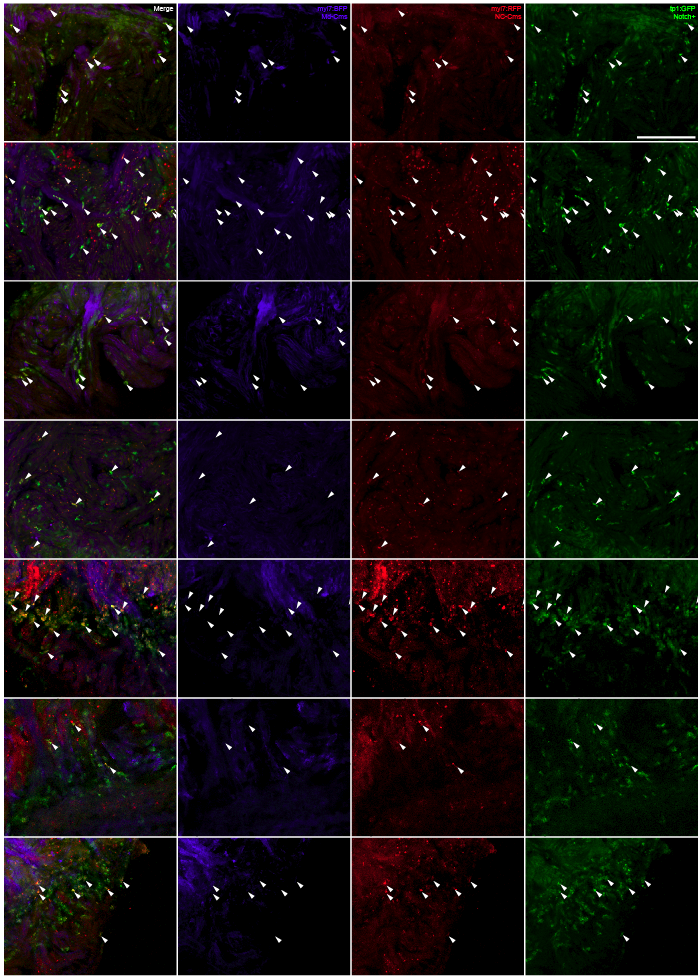

**Supplemental Figure 9. NC-Cms in the injury site are notch-responsive at 18hpCI.** bCm:KS;*sox10*:Cre;tp1:d2GFP zebrafish heart sections at 18hpCI. Images are localized to the injury site, proximal to the border zone. Notch-responsive (green) NC-Cms (red) are present in the injury site proximal to border (white arrowheads). Scale bar 100 µm.

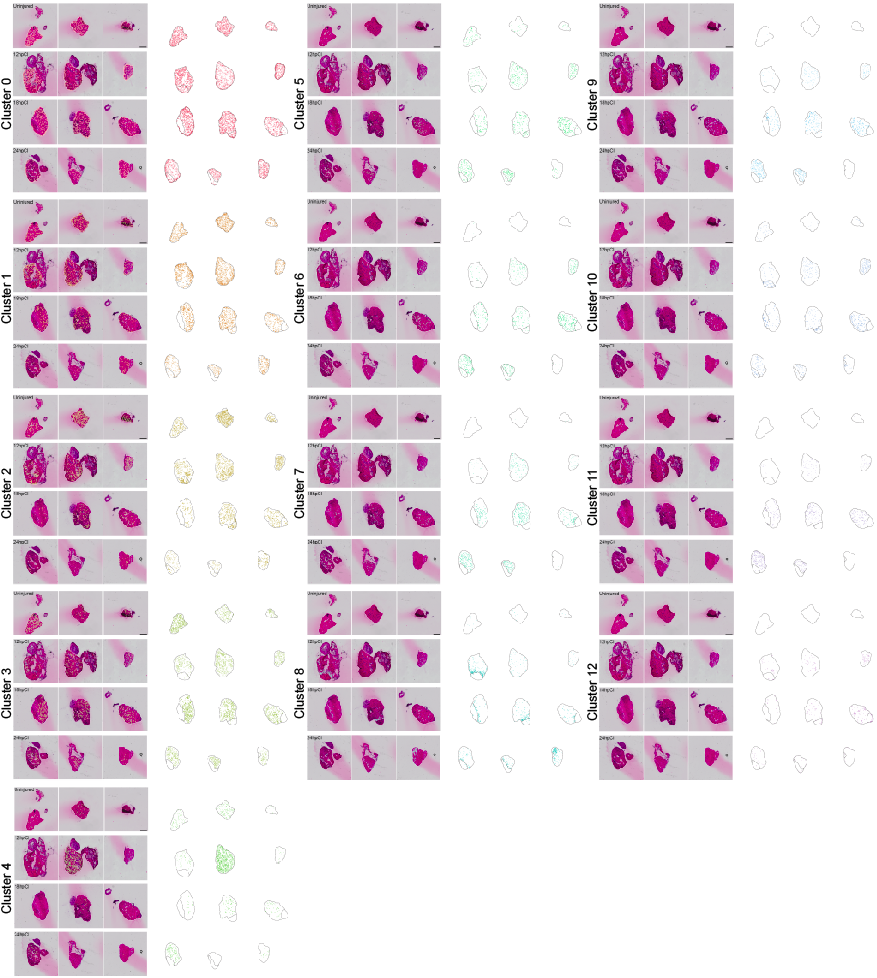

**Supplemental Figure 10. Spatially mapped cell clusters.** Visium HD 3’ biological replicates in Uninjured, 12hpCI, 18hpCI, and 24hpCI samples. Clustered cells are mapped onto tissue sections for visualization of cluster localization. Scale bars 100 µm.

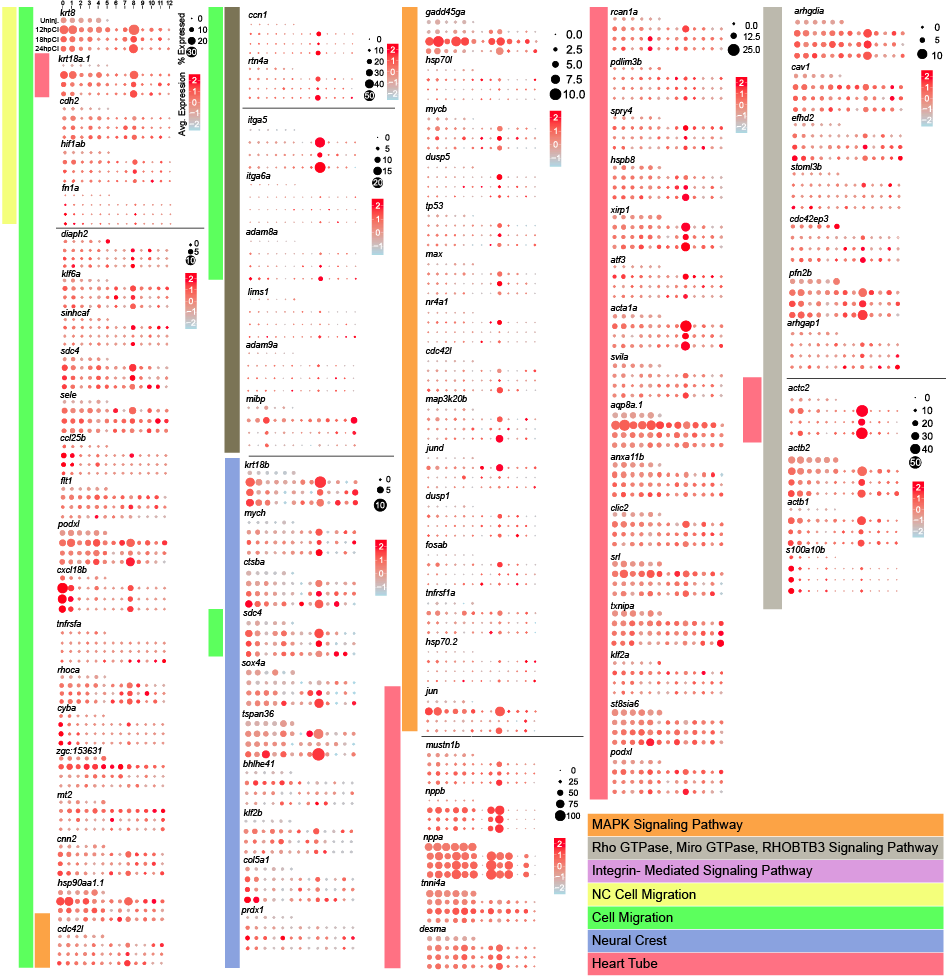

**Supplemental Figure 11. Post-injury Upregulated Ontology and Tissue expression annotation genes by cluster and timepoint.**

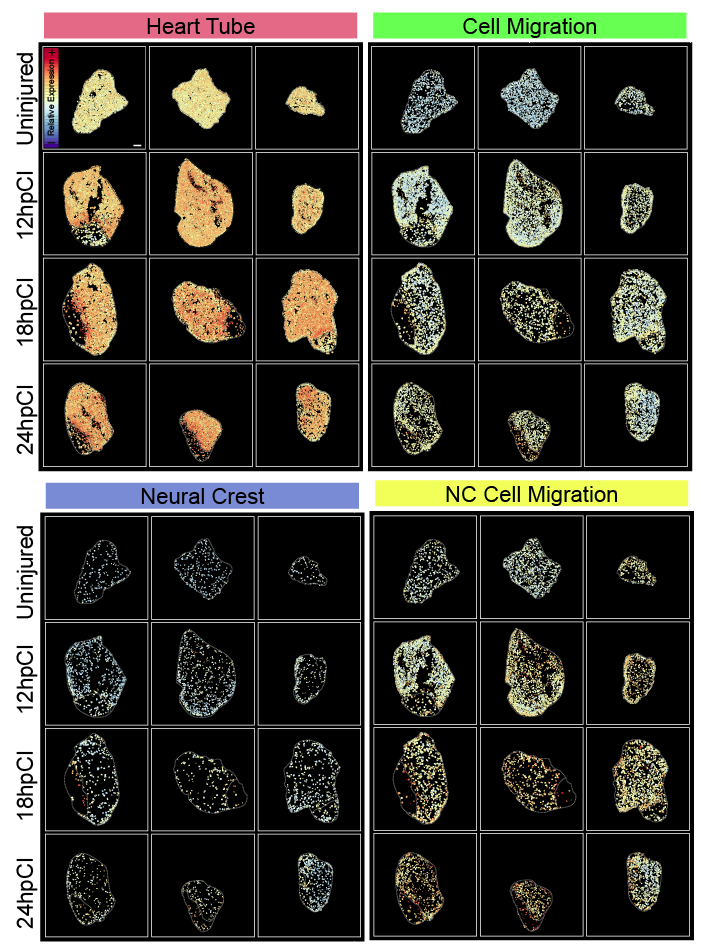

**Supplemental Figure 12. Spatial expression of Heart Tube, Cell Migration, Neural Crest, and Neural Crest Cell Migration gene set annotations.** Scale bar 100 μm.

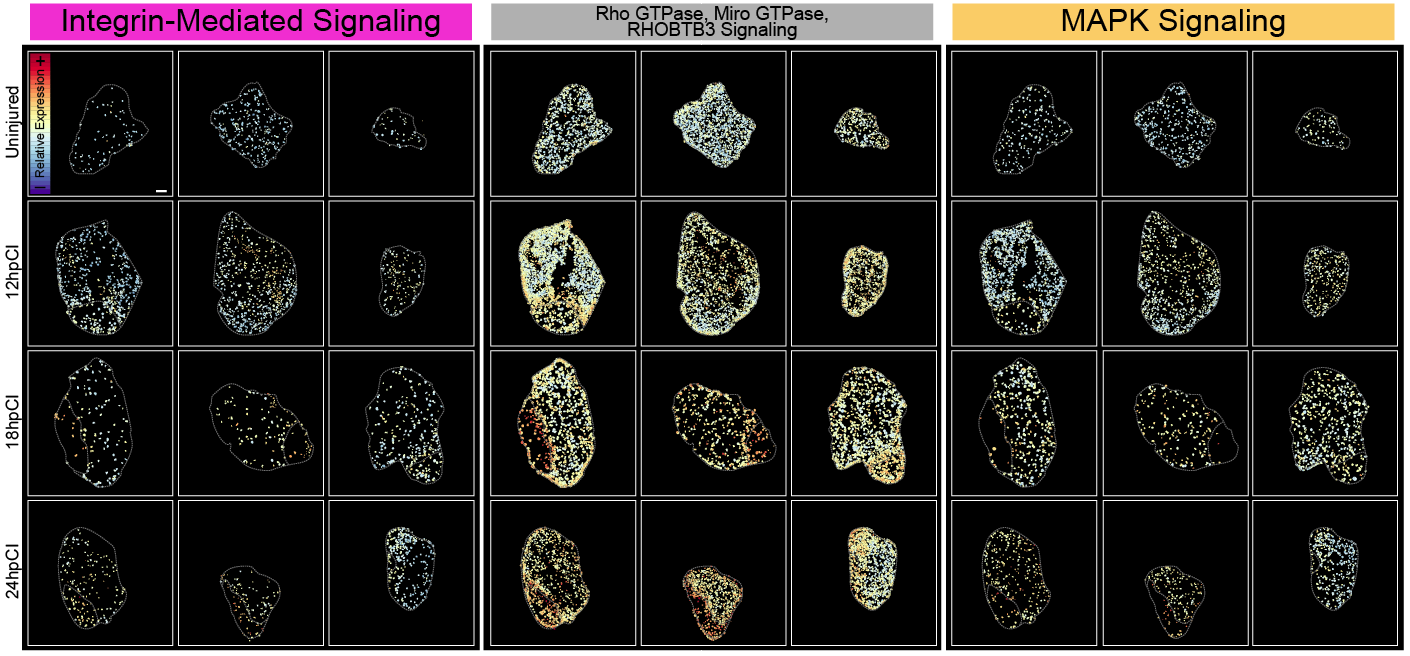

**Supplemental Figure 13. Spatial Expression of Integrin-mediated Signaling; Rho GTPase, Miro GTPase, and RHOBTB3 Signaling; and MAPK Signaling.** Scale bar 100 µm.

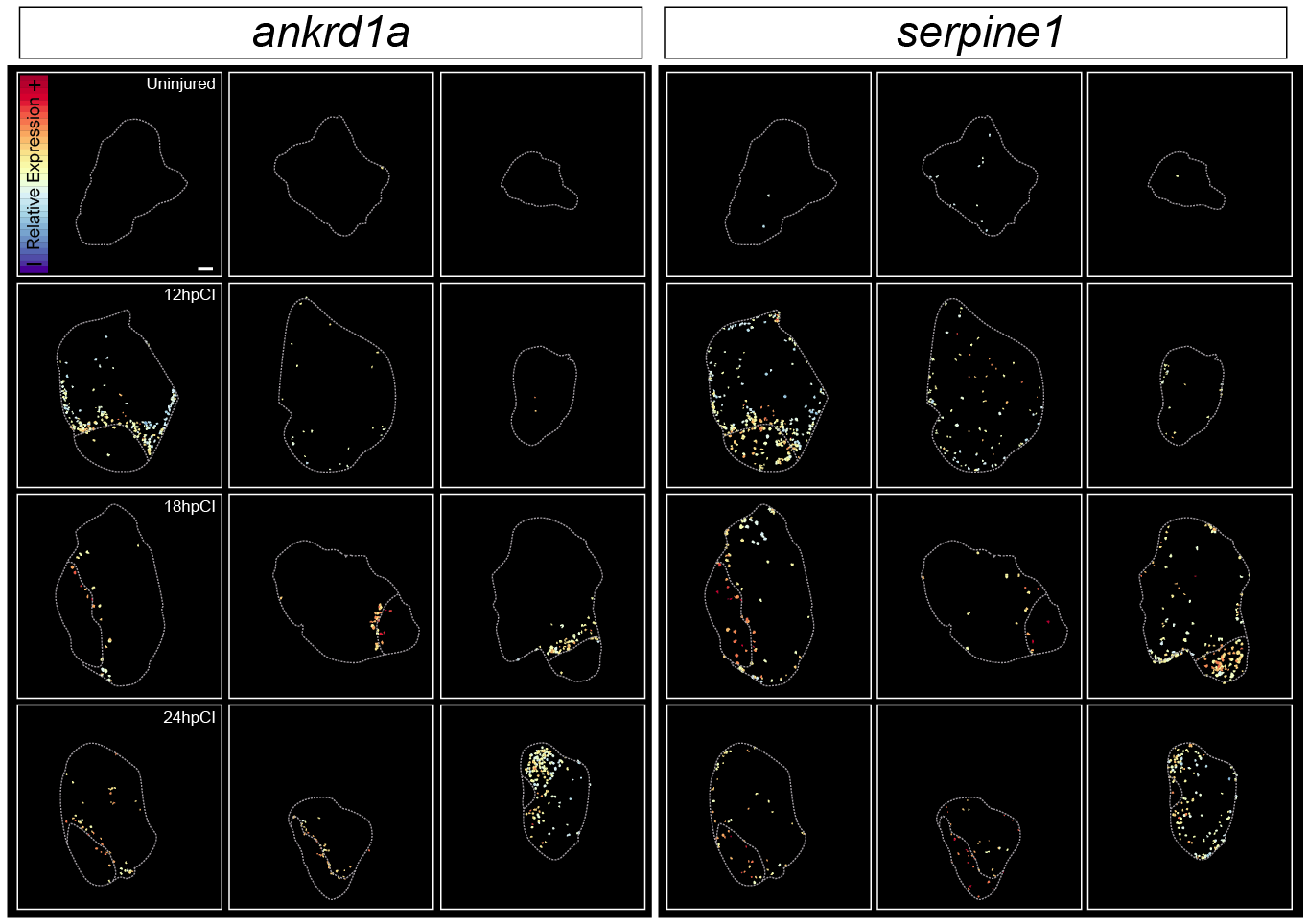

**Supplemental Figure 14. Spatial Expression of *ankrd1a* and *serpine1.*** Scale bar 100 μm.
