## Supplementary material for "Neural crest-derived cardiomyocytes are rapidly activated following zebrafish heart injury and necessary for heart regeneration": Movie legend/descriptions

**Movie 1. Motile NC-derived cells in the injury site at 3dpCI.** Ubb:Zebrabow heart at 3dpCI. Motile NC-derived cells (cyan, green) are visible in the injury site. Time in hh:mm format (upper left), beginning at 3dpCI.

**Movie 2. Motile NC-derived cells in the injury site at 7dpCI.** Ubb:Zebrabow heart at 7dpCI. Motile NC-derived cells (cyan, green) are visible in the injury site. Time in hh:mm format (upper left), beginning at 7dpCI.

**Movie 3. Motile NC-derived cells in the injury site at 14dpCI.** Ubb:Zebrabow heart at 14dpCI. Motile NC-derived cells (cyan, green) are visible in the injury site. Time in hh:mm format (upper left), beginning at 14dpCI.

**Movie 5. Stationary NC-derived cells in the injury site at 30dpCI.** Ubb:Zebrabow heart at 30dpCI. NC-derived cells (cyan, green) in the injury site do not exhibit motility. Time in hh:mm format (upper left), beginning at 30dpCI.

**Movie 6. Motile Notch-responsive NC-Cm cells in the injury site at 18hpCI.** bCm:KS;*sox10*:Cre;tp1:d2GFP heart at 18hpCI. Notch-responsive (green) NC-Cms (Red) exhibit motility in the injury site. Time in hh:mm format (upper left), beginning at 18hpCI.
